# GINIP, a regulator of GPCR neuromodulation, protects against cognitive decline in aging and in Alzheimer’s Disease

**DOI:** 10.64898/2026.12.23.776469

**Authors:** Clementine E. Philibert, Jong-Chan Park, Cairo De Souza, Zhiming Zhao, Sarah Kornfeld, Sabrina S. Shoily, Christopher Lucaj, Hideaki Yano, Barbara J. Caldarone, Mikel Garcia-Marcos

**Affiliations:** Department of Biochemistry & Cell Biology, Chobanian & Avedisian School of Medicine, Boston University, Boston, MA 02118, USA; Department of Biology, College of Arts & Sciences, Boston University, Boston, MA 02115, USA; Department of Pharmaceutical Sciences, Center for Drug Discovery, School of Pharmacy and Pharmaceutical Sciences, Bouvé College of Health Sciences, Northeastern University, Boston, MA 02115, USA; Mouse Behavior Core, Harvard Medical School, Boston, MA 02115, USA

## Abstract

G protein-coupled receptors (GPCRs) are metabotropic receptors responsible for the majority of neuromodulation. Although numerous GPCR-targeting drugs are used for the treatment of a wide range of neurological disorders, success has been limited for Alzheimer’s Disease (AD). This is in part due to the lack of specific GPCRs that can be targeted to achieve therapeutic benefit without overt side effects, highlighting the need for a deeper understanding of GPCR pathway components in the context of AD to identify potential new targets. Here, we describe the discovery that GINIP (Gα inhibitory interacting protein), a broad regulator of GPCR neuroinhibitory responses, is a protein that prevents age-associated cognitive decline and AD progression. Decreased abundance of GINIP in human brains correlates with faster cognitive decline with age and with AD, and loss of GINIP in mice caused age-dependent cognitive decline and accelerated the onset of dementia-related traits in a genetic model of AD, including loss of memory, amyloid plaque formation, and neuroinflammation. These findings identify GINIP as a protein that fosters cognitive resilience, thereby revealing a mechanism of regulation of GPCR responses that could be leveraged to envision strategies for restoring homeostatic brain activity in dementia.

## INTRODUCTION

G protein-coupled receptors (GPCRs) constitute the largest family of transmembrane receptors in the human genome and are the main mediators of neuromodulation as metabotropic receptors for virtually any neurotransmitter and for many neuropeptides (*1–3*). Based on this essential role in maintaining a proper balance between neural excitation and inhibition, dysregulation of GPCR signaling underlies numerous neurological diseases, making this family of receptors the target for a large number of drugs approved for clinical use in the treatment of neurological and neuropsychiatric disorders, like depression, schizophrenia and Parkinson’s disease (*4–8*). In contrast with this, developing GPCR-targeting drugs to treat Alzheimer’s Disease (AD) has been faced with limited success despite mounting evidence for the role of various GPCRs in the progression of the disease (*9–11*). For example, targeting muscarinic receptors for acetylcholine has held promise for a long-time based on the potential contribution of these receptors to the action of acetylcholinesterase inhibitors used as a first line of treatment for AD and related dementias (*12–16*). While recently developed positive allosteric modulators of the M1 muscarinic receptor have shown promise in ameliorating defects associated with AD and neurodegeneration (*17–24*), none of the drug candidates has reached approval for clinical use due to on-target mediated cholinergic adverse effects within and outside the central nervous system (*25*). Other examples of GPCR target candidates in AD for which the promise of novel therapeutics has not been fulfilled are metabotropic glutamate receptors, serotonin receptors, and adenosine receptors (*26–28*). A general challenge in therapeutic targeting of GPCRs is to achieve enough selectivity to prevent undesired side effects because these receptors tend to be broadly expressed across organs and/or brain regions. Moreover, developing drugs that only fine-tune GPCR responses, as opposed to switching them completely on or off, is difficult, especially if the purpose is targeting one out of a set of closely related receptors (e.g., one of the five muscarinic receptors) (*25*). These challenges highlight the need to gain a deeper understanding of GPCR signaling mechanisms in the context of AD to identify novel targets that could fulfill the promise of improving the trajectory of the disease.

The core elements of GPCR signal transduction are well understood— when a ligand, like a neurotransmitter, binds to a GPCR, it leads to the activation of heterotrimeric G proteins (Gαβγ) in the cytoplasm. These G proteins are molecular switches for which the on/off state is determined by their nucleotide binding status (*1, 29, 30*). GPCR stimulation leads to the formation of Gα-GTP and free Gβγ subunits that engage downstream targets to elicit cellular responses until GTP is hydrolyzed to GDP. Depending on the nature of the G protein activated, neurotransmitter responses can be neurostimulatory or neuroinhibitory (*31–33*). However, the fidelity of neuronal responses to GPCR inputs is governed by a large repertoire of regulatory proteins that fine-tune G protein activation and deactivation cycles (*34–36*). Most of these regulators alter the ability G proteins to bind or hydrolyze nucleotides, but we recently discovered that the neuronal protein GINIP (Gα inhibitory interacting protein a.k.a. PHF24 a.k.a. KIAA1045) broadly regulates neuroinhibitory GPCR responses without directly modulating the enzymatic activity of G proteins (*37, 38*). Instead, GINIP uses a unique mechanism to scale the relative strength of Gα-GTP vs. Gβγ signaling at inhibitory synapses, which is required to prevent imbalances of excitation and inhibition *in vivo* that result in increased susceptibility to chemically-induced seizures (*37*). The restricted expression of GINIP in neurons and certain brain regions (*37, 38*), along with a detailed understanding of the molecular and structural basis of its action on G proteins (*39*), makes this G protein regulator an attractive candidate to identify mechanisms of GPCR signaling regulation that could be selectively targeted for interventions in neurological disorders.

Despite the clear role of GINIP in tuning the excitability of brain neurons via regulation of GPCR neurotransmitter responses (*37*), the specific brain physiological processes it controls or how GINIP dysregulation might underlie the development of pathological states remain unknown. Motivated by recent human proteomic analyses showing a strong correlation between GINIP abundance and cognitive stability in aging individuals (*40*), we started exploring the causal relationship between GINIP expression and memory using mouse models. Our results revealed not only that GINIP is required to preserve cognitive function under physiological conditions, but also that it protects against the development of behavioral and pathological hallmarks of AD.

## RESULTS

### Loss of GINIP causes age-dependent cognitive defects

GINIP has been recently identified as one of the proteins whose abundance in the dorsolateral cortex of human brains correlates most strongly with cognitive stability at old age (*40*) (**Fig. 1A**, *left*). To determine if there is a causal relationship between loss of GINIP and cognitive decline with age, we compared GINIP knock-out (KO) mice (i.e., homozygous GINIP 1a/1a mice) (*37*) with GINIP wild-type (WT) littermates (i.e., homozygous GINIP +/+ mice) in three different paradigms of memory at 3 and 12 months of age (3m-old and 1y-old, respectively) (**Fig. 1A**, *right*). The three experimental paradigms were the Water T-Maze (WTM, **Fig. 1B**), the Spatial Novelty Y-Maze (SNYM, **Fig. 1C**), and Contextual and Cued Fear Conditioning (CCFC, **Fig. S1**).

**Figure 1.**
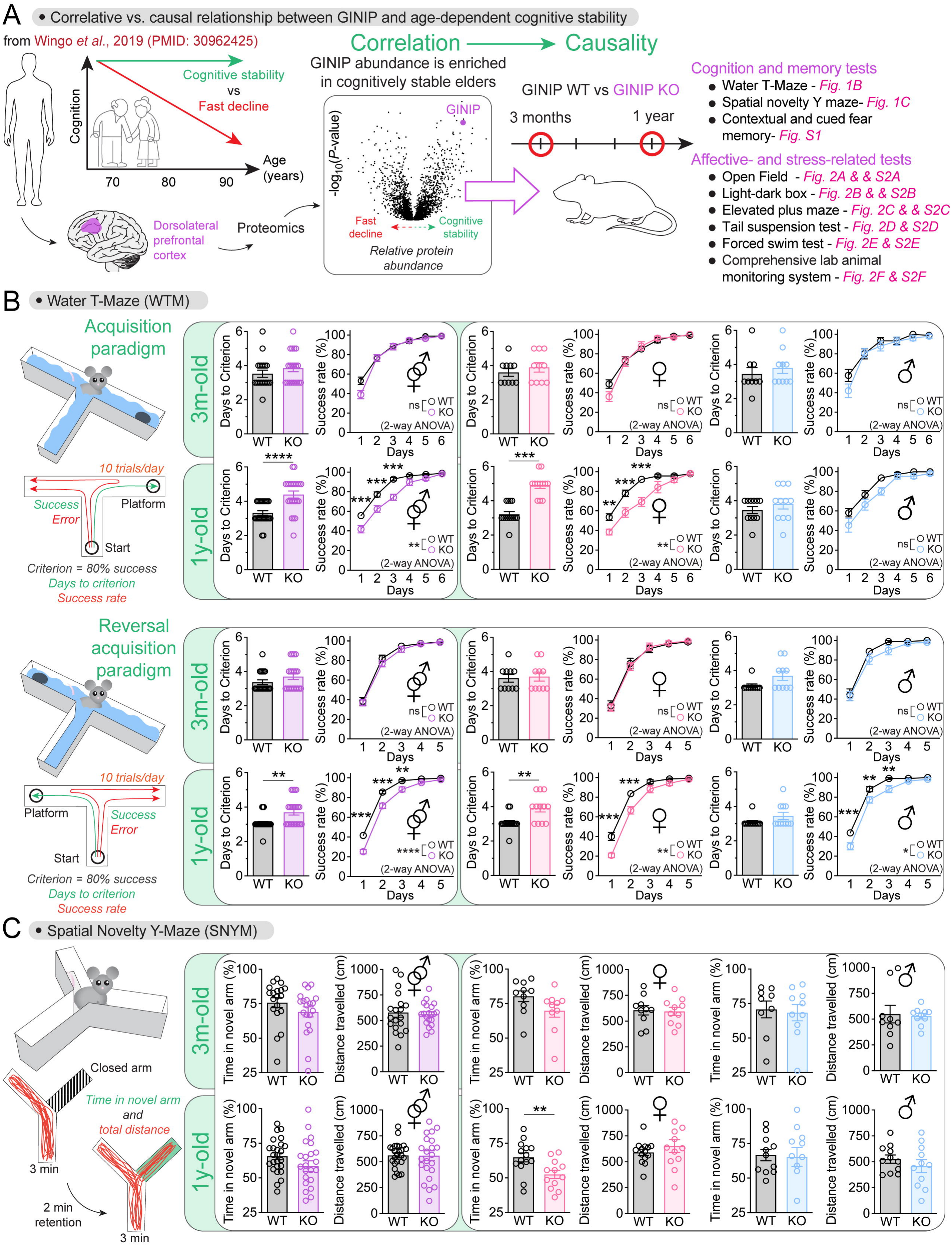
Loss of GINIP causes age-dependent cognitive decline. **(A)** *Left*, GINIP protein abundance in brain correlates with age-dependent cognitive stability in humans (*40*). *Right*, experimental design to determine whether loss of GINIP causes age-dependent cognitive defects in mice. **(B)** Loss of GINIP causes spatial learning and memory defects in 1y-old, but not 3m-old, mice. Learning and memory were assessed with the acquisition (*top*) and reversal acquisition (*bottom*) paradigms in the water T-maze (WTM). Graphs on the left correspond to males and females together, whereas graphs on the middle and the right correspond to females alone and males alone, respectively. Mean ± SEM, n= 9-14 mice per genotype and sex (see *Methods* for exact group numbers), ns non-significant, \**p* < 0.05, \*\**p* < 0.01, \*\*\**p* < 0.001, \*\*\*\**p* < 0.0001, two-way ANOVA for genotype x days, with multiple comparisons at each day using Holm-Šídák test. **(C)** Loss of GINIP causes working memory defects in 1y-old, but not 3m-old, mice. Working (short-term) memory was assessed with the Spatial Novelty Y-Maze (SNYM). Graphs on the left correspond to males and females together, whereas graphs on the middle and the right correspond to females alone and males alone, respectively. Mean ± SEM, n= 9-14 mice per genotype and sex (see *Methods* for exact group numbers), \*\**p* < 0.01, unpaired *t*-test.

In the acquisition paradigm of the WTM (*41*), which evaluates long-term spatial learning, 1y-old GINIP KO mice displayed impaired performance compared to GINIP WT, as evidenced by longer times to achieve the criterion (i.e. 80% successful trials) and by having a lower success rate over time, whereas 3m-old GINIP KO mice showed no difference from GINIP WT (**Fig. 1B**, *top*). Similar conclusions were drawn from the reversal acquisition paradigm of the WTM (*41*), which evaluates long-term spatial reversal learning (**Fig. 1B**, *bottom*). These differences in the WTM paradigm reached statistical significance when both males and females were analyzed together (**Fig. 1B**, *left*), and stratification of the analysis by sex revealed that the differences observed in 1y-old GINIP KO mice achieved statistical significance for females (**Fig. 1B**, *middle*), while a trend in the same direction observed in males did not reach statistical significance (**Fig. 1B**, *right*). These results indicate that loss of GINIP causes age-dependent defects in memory, which are potentially more pronounced in females than in males. Along the same lines, assessment of short-term spatial and reference memory with the SNYM (**Fig. 1C**) (*42*), revealed impaired performance in 1y-old GINIP KO female mice (**Fig. 1C**, *middle*), but not in males (**Fig. 1C**, *right*), or in 3m-old GINIP KO mice regardless of sex (**Fig. 1C**, *left*). More specifically, 1y-old GINIP KO female mice spent less time in the novel arm than GINIP WT counterparts, while total distance travelled was unaffected (**Fig. 1C**, *middle*).

In contrast to the observations above establishing a causal relationship between loss of GINIP and age-dependent defects in spatial and short-term memory, the CCFC paradigm, which assesses acquisition and retrieval of associative fear memory (*43, 44*), revealed no differences between GINIP KO and WT regardless of age (**Fig. S1**). These results indicate that GINIP is specifically required for some types of memory but not others. We did observe a difference during fear conditioning training as 1y-old GINIP KO females exhibited significantly less freezing immediately following the second shock (**Fig. S1**), which might suggest altered acute fear or nociceptive processing, possibly in agreement with previous observations that GINIP is involved in pain sensation (*45*). In summary, loss of GINIP specifically impairs long-term learning and reversal learning, as well as spatial and reference memory, but not associative fear memory, with a sexual dimorphism of more pronounced differences in females than in males.

### Loss of GINIP does not alter affective- and stress-related behaviors

To rule out that the defects in learning and memory observed in older mice were secondary to other GINIP KO behavioral traits associated with altered exploration, mood, and/or stress, we ran a battery of tests to evaluate the impact of loss of GINIP on anxiety-like and stress-responsiveness bahaviors, as well as on overall metabolic function. For anxiety-like behavior, we used the following three paradigms: the Open Field (OF, **Fig. 2A**), the Light/Dark Box (LDB, **Fig. 2B**), and the Elevated Plus Maze (EPM, **Fig. 2C**). In these three paradigms, neither 1y-old nor 3m-old GINIP KO mice showed differences from GINIP WT, spending equal time in the center of the arena in the OF (**Fig. 2A**), in the illuminated side of the LDB (**Fig. 2B**), and in the open arms in the EPM (**Fig. 2C**). Locomotion (**Fig. 2A**) and exploration (**Fig. 2B, 2C**) in GINIP KO mice were also similar to those of GINIP WT. We also found no differences between GINIP KO and GINIP WT mice when the analysis was stratified by sex (**Fig. S2A, S2B, S2C**).

**Figure 2.**
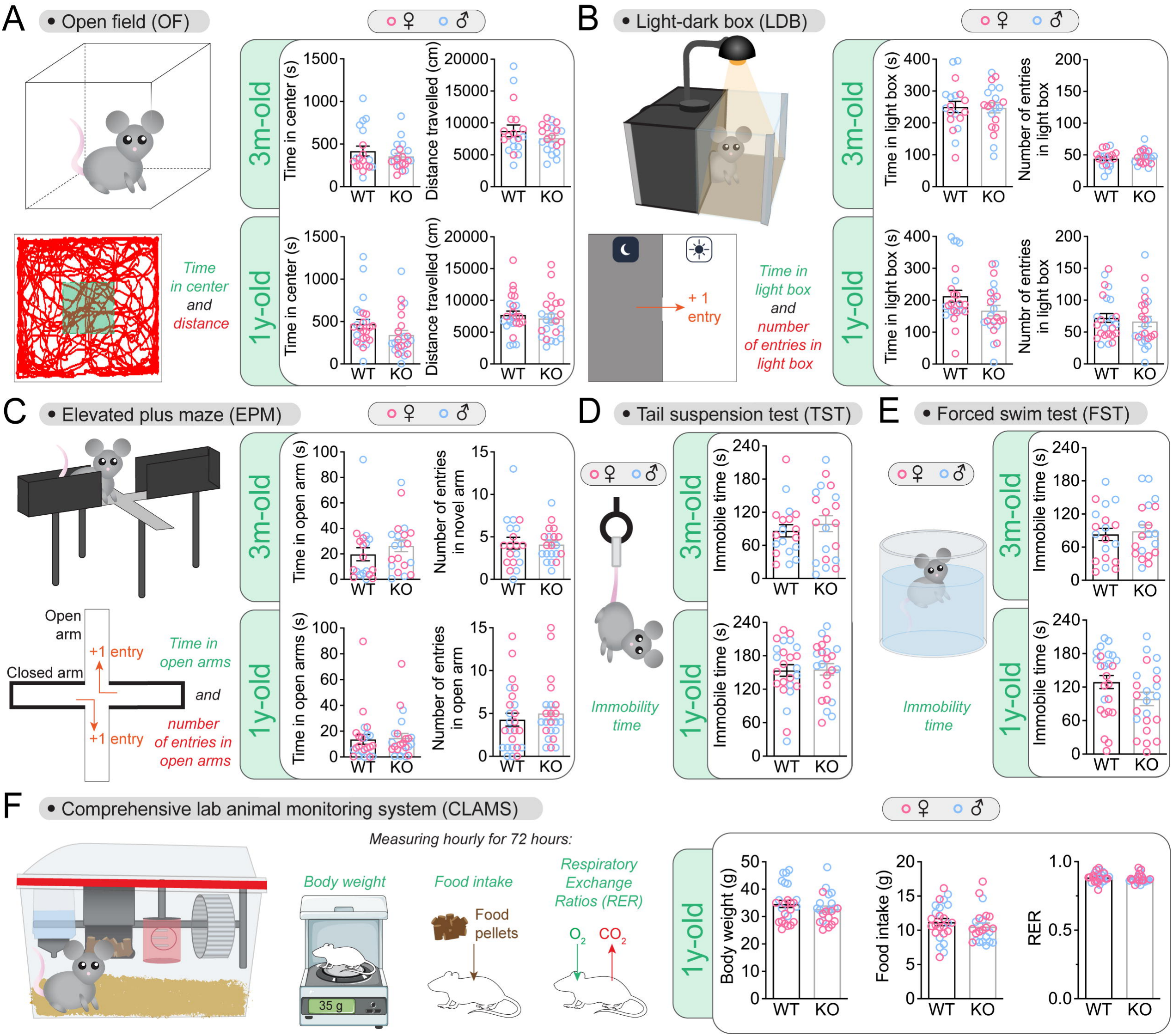
Loss of GINIP does not alter affective- and stress-related behaviors. **(A)** Loss of GINIP does not alter locomotion or anxiety-like behavior. Locomotion and anxiety-like behavior were assessed in the open field (OF) paradigm. **(B and C)** Loss of GINIP does not alter unconditioned anxiety behaviors. Anxiety was assessed with the light-dark box (LDB) in (**B**) and with the elevated plus maze (EPM) in (**C**). **(D and E)** Loss of GINIP does not alter stress-responsiveness. Stress-responsiveness was assessed with the tail suspension test (TST) in (**D**) and with the forced swim test (FST) in (**E**). **(F)** Loss of GINIP does not alter metabolism readouts is 1y-old mice. Mouse metabolic parameters were assessed with the comprehensive lab animal monitoring system (CLAMS). All graphs correspond to males and females together (see **Fig. S2** for results stratified by sex). Mean ± SEM, n= 9-14 mice per genotype and sex (see *Methods* for exact group numbers). No statistical differences (unpaired *t*-test) were observed between WT and KO for any of the behaviors shown in this figure

Next, we assessed stress-responsiveness using two paradigms: the Tail Suspension Test (TST, **Fig. 2D**) and the Forced Swim Test (FST, **Fig. 2E**), which revealed no differences between GINIP KO and WT mice at any of the two ages analyzed when females and males were analyzed together. This lack of differences was largely reproduced when females and males were analyzed separately (**Fig. S2D**), with the exception that 1y-old GINIP KO males displayed an increased resilience to stress (**Fig. S2E**). Although this indicates that GINIP KO males might have a lower propensity for stress-responsiveness, it does not affect the conclusions drawn from the analysis of learning and memory traits.

Finally, we used the Comprehensive Lab Animal Monitoring System (CLAMS) to systematically evaluate metabolic parameters in 1y-old mice (**Fig. 2F**). We found that 1y-old GINIP KO mice showed no significant differences in metabolic parameters compared to GINIP WT mice (**Fig. 2F**) regardless of sex (**Fig. S2F**). Overall, these results indicate that loss of GINIP specifically impairs some learning and memory phenotypes in older mice without significantly altering affective or stress-related behaviors, or metabolic function.

### Loss of GINIP correlates with the progression of Alzheimer’s Disease

Alzheimer’s Disease (AD) is the most prevalent form of dementia. Barring familial cases of early onset AD, this disease manifests in older individuals and afflicts women more frequently than men (*46*). Because the main symptom of this disease is loss of cognitive function with major learning and memory defects, we followed up on our finding that loss of GINIP induces these types of defects in an age-dependent manner by exploring the potential involvement of GINIP in AD. For this, we mined recent proteomic studies in a large number (>400) of AD patients (*47, 48*), finding that GINIP expression is progressively downregulated in AD from its asymptomatic phase (**Fig. 3A**, *left*). This correlative observation is in keeping with another report showing that GINIP is a node of a network of neurotransmission proteins that is downregulated in asymptomatic AD (*47*) (**Fig. 3A**, *left*). This evidence supporting that GINIP is downregulated at early stages of AD suggests that its loss might influence the trajectory of the disease. Moreover, the loss of GINIP in AD does not seem to be simply a consequence of neuron loss because it is not observed in several other neurodegenerative diseases (*48, 49*) (**Fig. 3A**, *left*), with the exception of fronto-temporal dementia, which is also classified as an AD-like neurodegenerative dementia (*50*). This supports the notion that loss of GINIP might underlie the features of the disease rather than being a consequence of it. The motivation to pursue the investigation of GINIP in AD was bolstered by the fact that it has been identified as a putative AD target according to the NIA-funded Accelerating Medicines Partnership (AMP)-AD consortium (Agora; agora.adknowledgeportal.org). Overall, loss of GINIP correlates with the progression of AD in patients.

**Figure 3.**
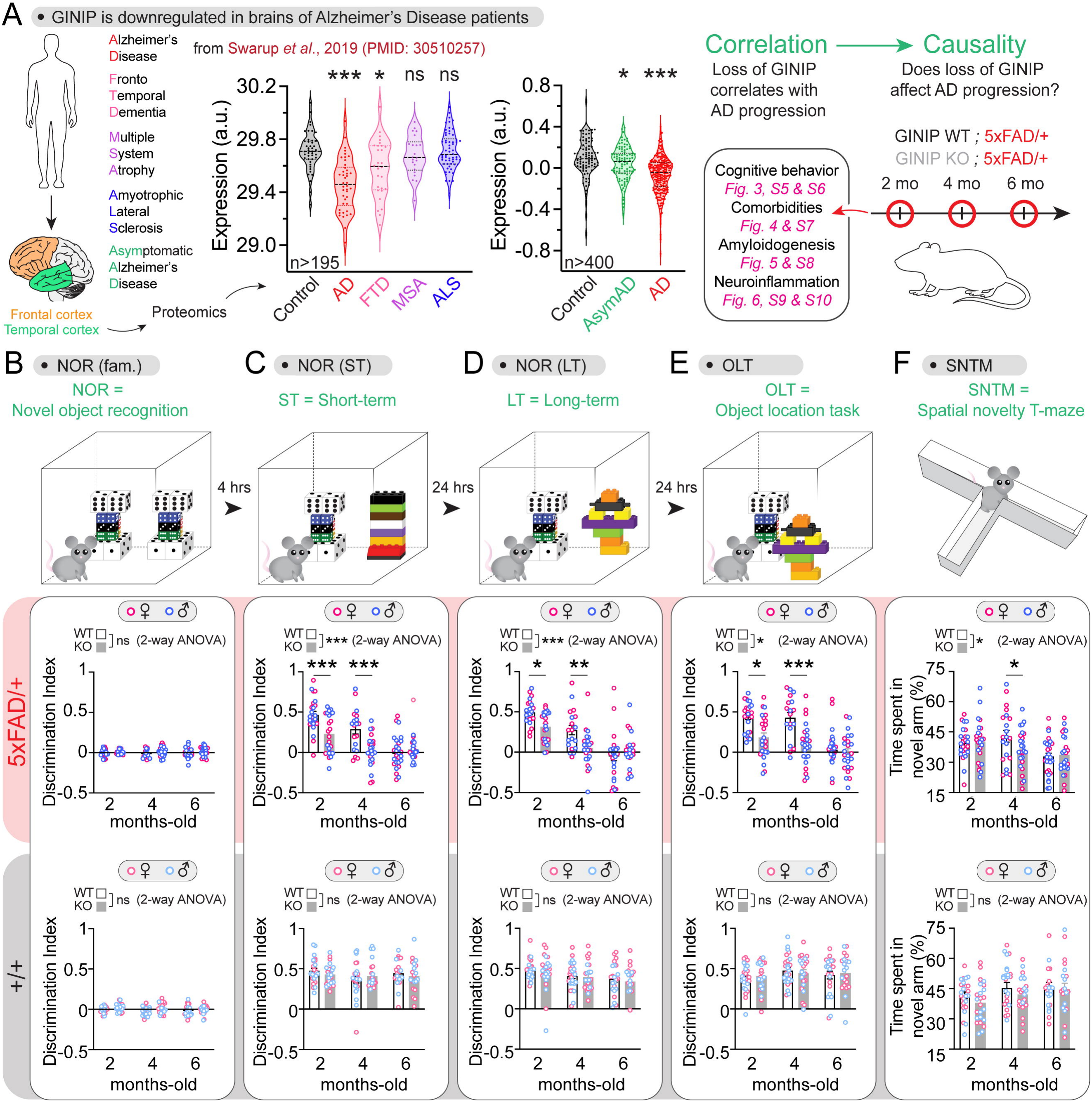
Loss of GINIP accelerates learning and memory defects in 5xFAD mice. **(A)** *Left*, GINIP protein abundance in brain is reduced in Alzheimer’s Disease from the asymptomatic phase (*47*). *Right*, experimental design to determine whether loss of GINIP alters the trajectory of different behavioral and pathological traits associated with Alzheimer’s Disease in mice. \**p* < 0.05, \*\*\**p* < 0.001, Kruskal-Wallis with multiple comparisons for each disease compared to control group using Dunn’s test. **(B, C,** and **D)** Loss of GINIP accelerates recognition memory defects in 5xFAD mice (5xFAD/+, top row of graphs), but has no effect on recognition memory in non-AD mice (+/+, bottom row of graphs). Recognition memory behaviors (short-term in (**C**) and long-term in (**D**) were assessed using the novel object recognition (NOR) paradigm after familiarization (see **B**). **(E)** Loss of GINIP accelerates spatial memory defects in 5xFAD mice (5xFAD/+, top graph), but has no effect on recognition memory in non-AD mice (+/+, bottom graph). Spatial memory (long-term) was assessed using the object location test (OLT) paradigm. **(F)** Loss of GINIP accelerates working memory defects in 5xFAD mice (5xFAD/+, top graph), but has no effect on recognition memory in non-AD mice (+/+, bottom graph). Working memory (short-term) was assessed using the spatial novelty T-maze (SNTM) paradigm. Graphs of panels **B**-**F** correspond to males and females together, (see **Fig. S4** for results stratified by sex). Mean ± SEM, n= 8-17 mice per genotype and sex (see *Methods* for exact group numbers), ns non-significant, \**p* < 0.05, \*\**p* < 0.01, \*\*\**p* < 0.001, two-way ANOVA for genotype x months, with multiple comparisons at each month using Holm-Šídák test.

### Loss of GINIP accelerates learning and memory defects in AD in mice

Based on the correlation between GINIP downregulation and AD in patients, we sought to determine if there is a causal relationship by assessing the impact of loss of GINIP on disease progression in a mouse model of AD (**Fig. 3A**, *right*). For this, we chose 5xFAD mice, a widely used and extensively characterized model of AD that rapidly develops cognitive deficits (*51, 52*), which would allow us to benchmark the effects of loss of GINIP against the large body of existing evidence with this AD model. As a first step, we investigated whether GINIP expression is altered in 5xFAD mice. We found that GINIP protein levels were unchanged in the cortex or hippocampus of 5xFAD (i.e., hemizygous 5xFAD/+ mice) compared to wild-type mice (i.e., homozygous +/+ mice) at 7 months of age (**Fig. S3**), when 5xFAD mice present high levels of amyloid-β (Aβ) plaques and of neuroinflammation markers (**Fig. S3**) and display advanced cognitive impairments (*51–53*). This is consistent with observations by others in the 5xFAD model using different approaches (*54–56*), but contrast with the reduced levels of GINIP in brains observed in human AD patients (*47, 48*). Whereas the discrepancy between the observations in mice and humans is not entirely surprising because the disease in the 5xFAD develops quickly due to the overexpression of an artificial amyloid-beta precursor protein (APP), the fact that GINIP levels are unchanged in this model represents an advantage to interpret the consequences of GINIP gene ablation in this context.

Next, we compared cognitive function phenotypes of GINIP KO mice with GINIP WT littermates in the AD background (i.e., hemizygous 5xFAD/+ mice) or a wild-type background (i.e., homozygous +/+ mice) at 2, 4, and 6 months of age (2m-old, 4m-old, and 6m-old, respectively) (**Fig. 3A**, *right*). These time points were chosen because GINIP KO mice are phenotypically normal at these ages and because traits of cognitive decline in 5xFAD mice develop progressively within this time frame (*51–53*), which would allow us to observe potential changes induced by the loss of GINIP. We evaluated the experimental groups in three different paradigms that test learning and memory associated with the hippocampus and/or cortex— i.e., Novel Object Recognition (NOR, **Fig. 3B, 3C, 3D**), the Object Location Test (OLT, **Fig. 3E**), and the Spatial Novelty T-Maze (SNTM, **Fig. 3F**).

The NOR paradigm is subdivided into three stages with different purposes: familiarization (fam.), short-term (ST) memory, and long-term (LT) memory (*53*). In the familiarization, which allows to estimate whether mice had any spatial preference for one object, no differences were observed between any of the four experimental groups (**Fig. 3B**), either for females or males (**Fig. S3A**). In the NOR (ST), which assesses short-term recognition memory, loss of GINIP (GINIP KO) led to marked defects compared to GINIP WT at 2m-old and 4m-old ages in the presence of the 5xFAD allele (5xFAD/+, **Fig. 3C**), but not in its absence (+/+, **Fig. 3C**). We found equivalent differences when the analysis was stratified by sex (**Fig. S3B**). Similar conclusions were drawn from the results in the NOR (LT) paradigm, which evaluates long-term recognition memory (**Fig. 3D**, **Fig. S3C**). Assessments in the NOR paradigm were followed up with the OLT, which evaluates long-term spatial recognition memory (*53*). OLT revealed impaired performance for GINIP KO mice compared to GINIP WT in the 5xFAD background, but not in the +/+ background, at 2m-old and 4m-old ages (**Fig. 3F**), regardless of sex (**Fig. S3D**). Finally, short-term spatial working and reference memory, assessed with the SNTM, was significantly deteriorated in 4m-old GINIP KO in the 5xFAD background but not in the +/+ background (**Fig. 3F**). Stratification of the analysis by sex revealed that the differences observed in 4m-old GINIP KO mice in 5xFAD background achieved statistical significance for females, but it was only a trend that did not reach significance for males (**Fig. S4E**). To rule out that the defects observed in learning and memory paradigms were secondary to other GINIP KO behavioral traits associated with altered exploration, we measured the total exploration time of objects in the NOR (**Fig. S5A, S5B, S5C**) and OLT (**Fig. S5D**), as well as the number of entries in the novel arm of the SNTM (**Fig. S5E**). We found that object exploration time (**Fig. S5A, S5B, S5C, S5D**) and T-maze novel arm exploration (**Fig. S5E**) for GINIP KO mice were similar to those for GINIP WT in both 5xFAD mice and +/+ mice. These results indicate that loss of GINIP worsens cognitive decline in the 5xFAD mouse model of AD.

### Loss of GINIP does not affect AD-related comorbidities in 5xFAD mice

Alongside cognitive decline, several comorbidities such as altered locomotion, affective, or stress response behaviors are well known to develop in AD patients (*57*) and in 5xFAD mice (*58*). To investigate the impact of loss of GINIP on AD-related comorbidities, we evaluated locomotion with the Open Field (OF, **Fig. 4A**) paradigm, and apathy-like behaviors using the Marble Burying (MB, **Fig. 4B**) and Nest Building (NB, **Fig. 4C**) paradigms in the 5xFAD/+ and the +/+ backgrounds. We found that loss of GINIP (GINIP KO) did not impact the locomotion of mice in the OF paradigm at 2m-, 4m- and 6m-old ages compared to GINIP WT mice (**Fig. 4A**) regardless of sex (**Fig. S6A**). Similarly, GINIP KO and GINIP WT mice showed no significant differences in the number of marbles buried (**Fig. 4B**) nor in the nesting score (**Fig. 4C**). This lack of differences was largely reproduced when females and males were analyzed separately (**Fig. S6B, S6C**). From the results obtained from the apathy-like behavioral paradigms, we generated a composite score of apathy-like behavior as described previously (*58*). As expected, composite scores were higher at all ages and in both sexes of 5xFAD compared to +/+ mice, but we found no differences between GINIP WT and KO mice regardless of the 5xFAD background status (**Fig. 4D, S6D**). Overall, these results indicate that loss of GINIP specifically impairs cognitive function with major learning and memory defects without significantly altering locomotion or apathy-like behaviors.

**Figure 4.**
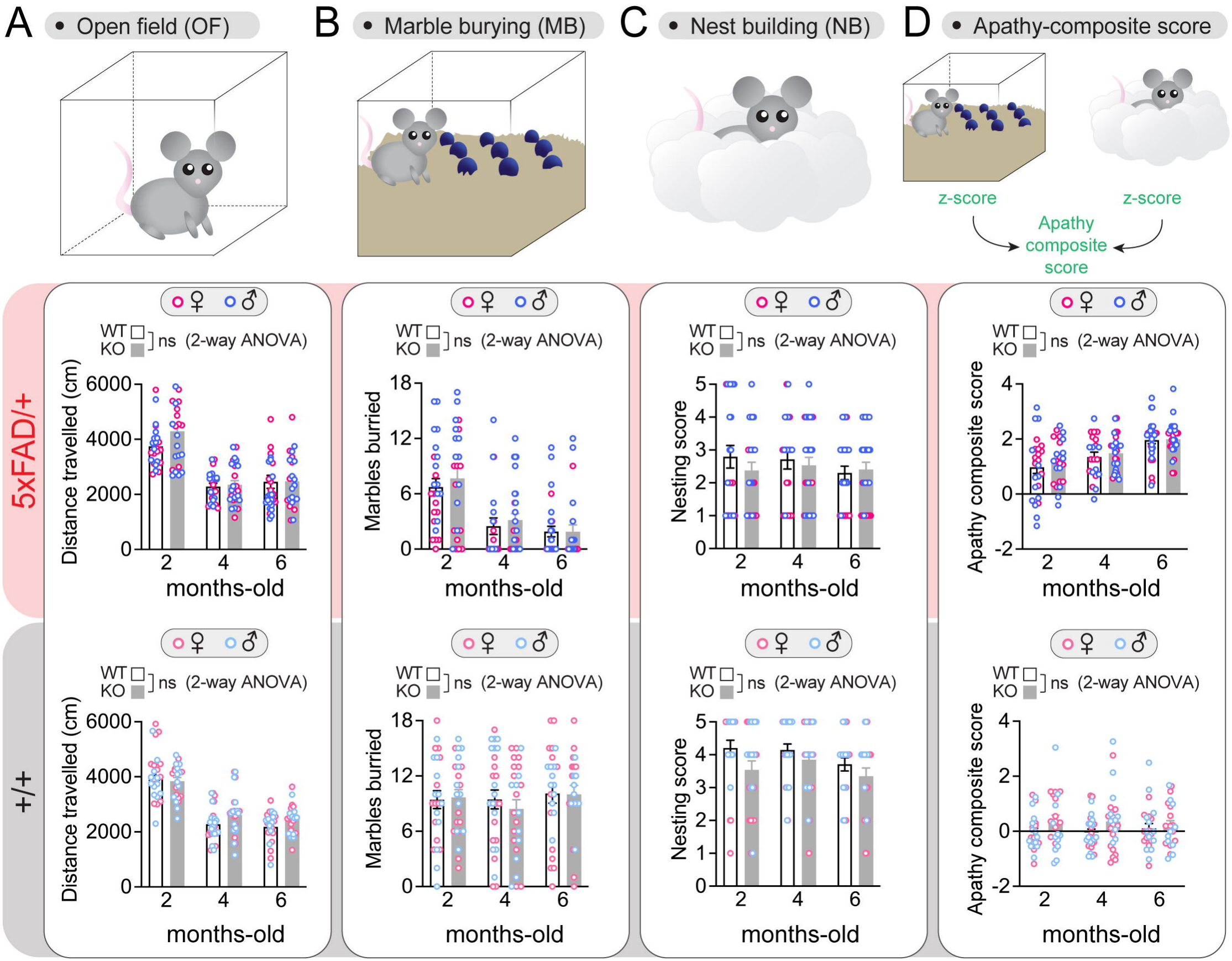
Loss of GINIP does not affect locomotion and apathy-like behaviors in 5xFAD mice. **(A)** Loss of GINIP does not alter locomotion in neither 5xFAD mice (5xFAD/+, top row of graphs) nor in non-AD mice (+/+, bottom row of graphs). Locomotion was assessed in the open field (OF) paradigm. **(B, C,** and **D)** Loss of GINIP does not alter apathy-like behaviors in either 5xFAD mice (5xFAD/+, top row of graphs) or in non-AD mice (+/+, bottom row of graphs). Apathy-like behavior was assessed with the marble burying (MB) paradigm in (**B**) and with the nest building (NB) paradigm in (**C**). An apathy composite z-score was calculated from the MB and NB results in (**D**). Graphs correspond to males and females together, (see **Fig. S6** for results stratified by sex). Mean ± SEM, n= 8-17 mice per genotype and sex (see *Methods* for exact group numbers), ns non-significant, two-way ANOVA for genotype x months, with multiple comparisons at each month using Holm-Šídák test.

### Loss of GINIP enhances amyloidogenesis in 5xFAD mice

Given the effect of GINIP loss on the cognitive function of 5xFAD mice, we sought to determine the extent to which loss of GINIP affects the severity and/or rate of appearance of AD-related pathological traits. The most prominent pathological hallmark of AD is amyloidogenesis, which refers to the misfolding, aggregation, and deposition of normally soluble Aβ peptide into insoluble fibrillar structures that give rise to amyloid plaques (*59*). For this, brains were harvested from mice used in the behavioral assays described above and subjected to immunostaining for Aβ (**Fig. 5A**). Quantification of the number of amyloid plaques formed in the parahippocampal cortex and hippocampus of 5xFAD/+ mice revealed that loss of GINIP leads to a significant increase of the number of amyloid plaques in the cortex of 4m-old mice compared to GINIP WT mice in 5xFAD/+ background (**Fig. 5B**), whereas no differences were observed in the hippocampus of 5xFAD/+ mice (**Fig. 5C**). As expected, no Aβ plaques were detectable in the cortex nor the hippocampus of +/+ mice regardless of GINIP status at 2, 4, or 6m-old ages (**Fig. S7A**), or in 1y-old mice (**Fig. S7B**), ruling out that the previously observed learning and memory defects in 1y-old GINIP KO (**Fig. 1**) correlate with amyloid plaque accumulation. These results indicate that worsening of cognitive impairment caused by the ablation of GINIP in 5xFAD mice correlates with enhanced Aβ plaque accumulation.

**Figure 5.**
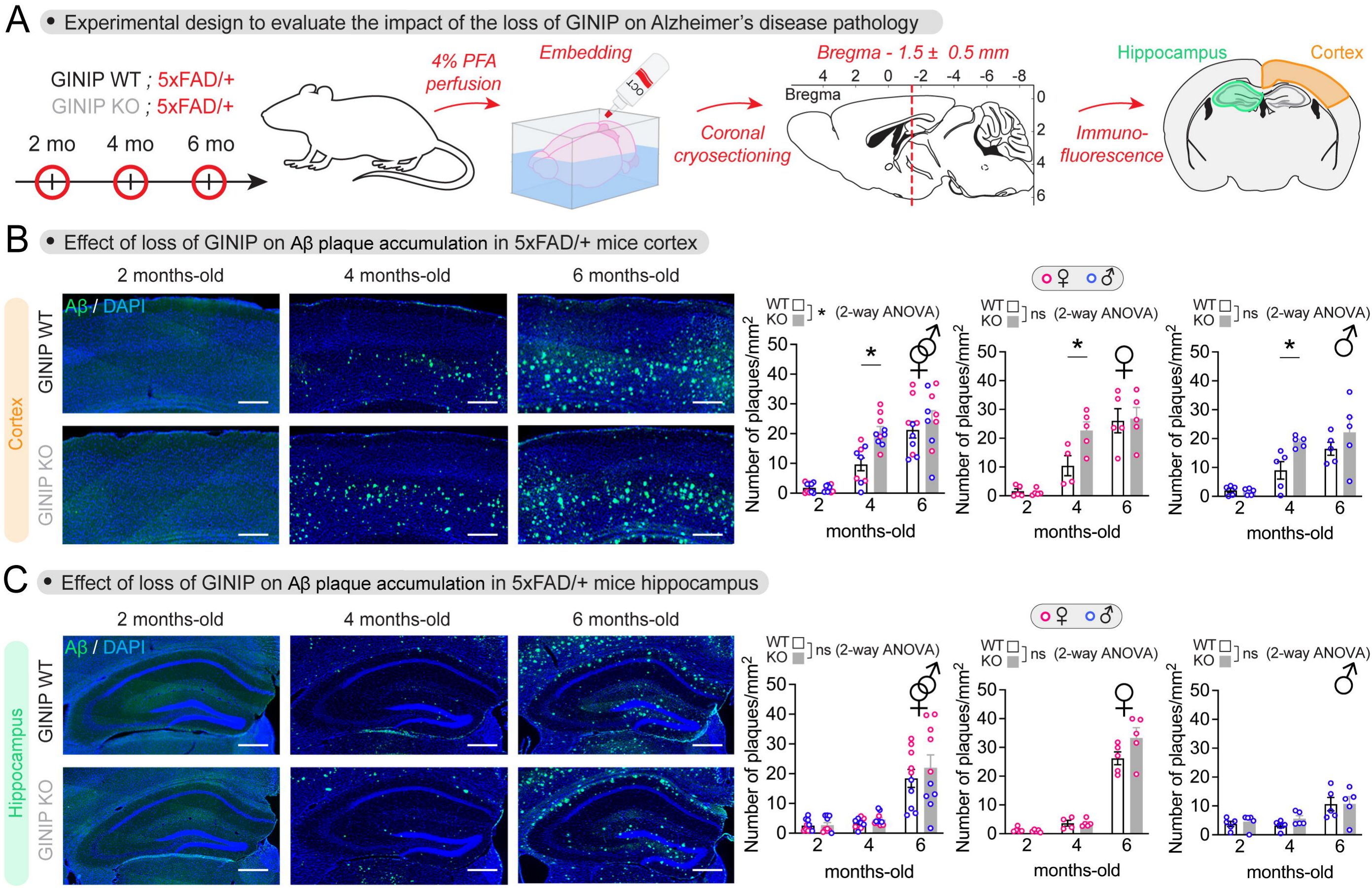
Loss of GINIP accelerates amyloidogenesis in the cortex of 5xFAD mice. **(A)** Experimental design to determine whether loss of GINIP alters the trajectory of pathological traits associated with Alzheimer’s Disease in mice. **(B)** Loss of GINIP accelerates amyloid plaque accumulation in the cortex. Brain slices from GINIP WT and GINIP KO mice in the 5xFAD background (5xFAD/+) were stained for Aβ and DAPI (images on the left, scale bars = 200 µm) and the number of plaques quantified (graphs on the right). **(C)** Loss of GINIP does not affect amyloid plaque accumulation in the hippocampus. Brain slices were stained and analyzed as in (**B**). Left graphs correspond to males and females together, whereas middle and right graphs correspond to females alone and males alone, respectively. Mean ± SEM, n= 4-5 mice per genotype and sex (see *Methods* for exact group numbers), ns non-significant, \**p* < 0.05, two-way ANOVA for genotype x months, with multiple comparisons at each months using Holm-Šídák test.

### Loss of GINIP exacerbates neuroinflammation in 5xFAD mice

Alongside amyloidogenesis, chronic neuroinflammation is a major pathological hallmark of AD (*60*). We assessed both microgliosis (**Fig. 6A**) and astrogliosis (**Fig. 6B**) in mice with a 5xFAD/+ or a +/+ background in the presence (WT) or absence (KO) of GINIP by immunostaining analysis of brains from the same animal cohorts used for behavioral assays. In the 5xFAD/+ background, loss of GINIP led to increased microgliosis, as determined by Iba1 staining, in the cortex (**Fig. 6A**, *top*) but not in the hippocampus (**Fig. 6A**, *bottom*). Differences were evident at 4m-old age even when males and females were analyzed separately (**Fig. 6A**). No differences in microglial reactivity were observed between GINIP WT and KO in the cortex or hippocampus of +/+ mice at any of the ages investigated, including 1-y-old mice (**Fig. S8**). All these observations were mirrored when astrogliosis was assessed by GFAP staining (**Fig. 6B**, **S9**). Taken together, these results show that loss of GINIP worsens not only Aβ plaque accumulation but also neuroinflammation in AD mouse models.

**Figure 6.**
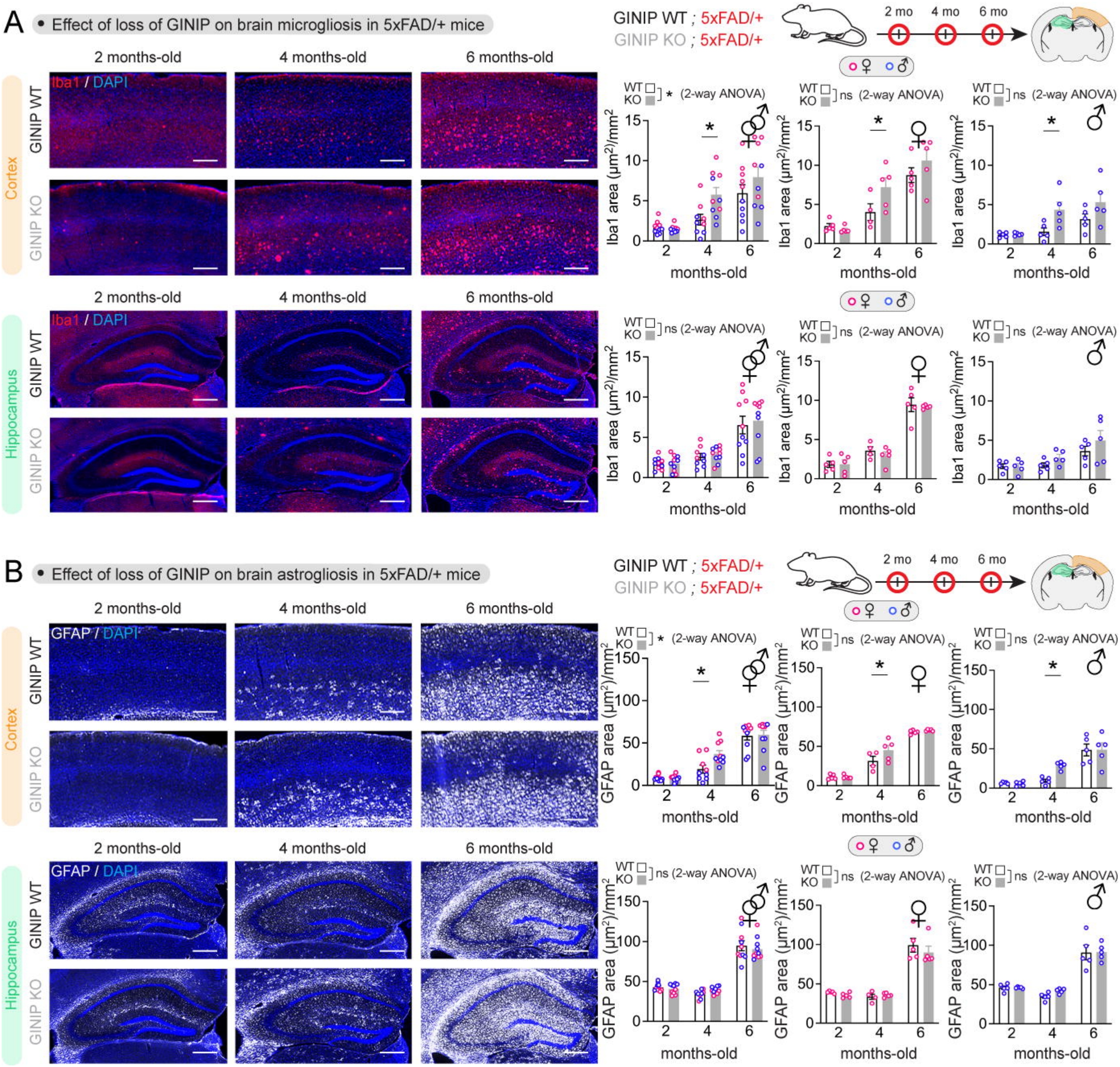
Loss of GINIP accelerates neuroinflammation in the cortex of 5xFAD mice. Loss of GINIP accelerates microgliosis (**A**) and astrogliosis (**B**) in the cortex (*top row of images and graphs*) but not the hippocampus (*bottom row of images and graphs*) of 5xFAD mice. Brain slices from GINIP WT and GINIP KO mice in the 5xFAD background (5xFAD/+) were stained for Iba1 and DAPI (**A**, images on the left, scale bars = 200 µm) or GFAP and DAPI (**B**, images on the left, scale bars = 200 µm) and the area of positive signal for each marker quantified (graphs on the right). Left graphs correspond to males and females together, whereas middle and right graphs correspond to females alone and males alone, respectively. Mean ± SEM, n= 4-5 mice per genotype and sex (see *Methods* for exact group numbers), ns non-significant, \**p* < 0.05, two-way ANOVA for genotype x months, with multiple comparisons at each months using Holm-Šídák test.

## DISCUSSION

The main advance in this work is the discovery that loss of GINIP causes cognitive defects in the context of aging and of AD development in mice. These findings provide direct evidence to support that loss of GINIP is the cause of correlations observed in humans, suggesting acceleration of cognitive decline with age and of AD development when GINIP expression in the brain is downregulated (*40, 47, 48*). Since GINIP is dispensable for adequate cognitive function in the absence of the challenges posed by either aging or AD, our results indicate that interventions to modulate GINIP or GINIP-mediated mechanisms could be suitable to achieve therapeutic benefit in the future. As opposed to GPCRs or many other components of their downstream signaling pathways, GINIP expression is largely restricted to neurons (*37, 38*). This limits the potential adverse effects that could arise from altering its function, which is in agreement with observations by us and others, indicating that GINIP KO mice are largely phenotypically normal in the absence of intrinsic or extrinsic challenges (this work and (*37, 45*)). In addition to the potential therapeutic implications of targeting GINIP, the results presented here reveal the physiological role of a molecular mechanism of GPCR signaling regulation that broadly affects neurotransmission and the pathological consequences of its dysregulation.

The most likely mechanism by which GINIP preserves cognitive function in aging and in AD is through its ability to regulate neuromodulatory responses that maintain inhibitory control and circuit stability. GINIP modulates G_i/o_ protein signaling downstream of multiple neuromodulatory receptors, allowing it to fine-tune neuronal excitability across neural networks (*37, 38*). Thus, disruption of the balance of G_i/o_-dependent signaling pathways upon loss of GINIP and the consequent imbalance in excitability might underlie the dysregulation of learning and memory. This framework is consistent with substantial evidence indicating that age-dependent cognitive decline is associated with imbalances between excitation and inhibition, network hyperexcitability, and reduced coordination of neuronal activity (*61*). Similar alterations are observed early in AD, where deficits in inhibitory control precede extensive neurodegeneration and correlate with cognitive impairment (*62, 63*). Thus, our findings suggest that GINIP serves as a resilience factor that fosters adequate neuromodulatory inhibition in neural circuits during aging and in AD. Loss of GINIP likely precipitates the consequences of pre-existing inhibitory instability driven by age or disease-associated perturbations. In other words, GINIP loss may lower the threshold at which inhibitory instability translates into measurable cognitive dysfunction. This convergence on sensitization to pre-existing deficits also provides a parsimonious explanation for why loss of GINIP produces no effect in young animals, where such pre-existing conditions do not exist. While our findings support a role for GINIP in stabilizing neuroinhibitory control, the specific circuit-level alterations through which GINIP deficiency impairs cognition remain to be determined and warrant further investigation.

GINIP deficiency exacerbates AD progression, but not all AD-associated behavioral impairments are affected proportionately. More specifically, loss of GINIP accelerates cognitive defects but not other behaviors associated with AD co-morbidities. This dissociation suggests that GINIP-dependent signaling selectively impacts neural circuits underlying cognition rather than broadly influencing all AD-related traits. In this regard, the preferential exacerbation of pathological hallmarks of AD, like amyloid plaque formation and neuroinflammation, in the cortex but not in the hippocampus raises the possibility that GINIP plays a more prominent role in stabilizing cortical circuits, where inhibitory neuromodulatory control is critical for large-scale network integration (*64, 65*). Along the same lines, the manifestation of enhanced pathology in the cortex but not in the hippocampus in GINIP KO animals might suggest that the role of GINIP depends on the stage of the disease. There is consensus that amyloidogenesis in AD initially emerges in the hippocampus and subsequently spreads to the cortex (*66–68*). Thus, it is possible that GINIP, which is expressed at high levels both in the cortex and the hippocampus, becomes increasingly important at later stages of disease to affect progression rather than initiation of the disease. Dissecting the temporal and regional specificity of GINIP function will be essential to understand how its loss shapes the trajectory of the disease.

Our results also reveal a sexual dimorphism in the cognitive consequences of loss of GINIP, with female mice displaying heightened vulnerability to learning and memory defects. It is therefore conceivable that the role of GINIP in cognitive function might underlie the well-documented higher prevalence of AD in females versus males in both humans (*46, 69*) and mice (*52, 70, 71*), and the accelerated decline of cognitive function in women at later stages of aging (*72–74*). This would be in agreement with emerging evidence suggesting that male and female brains differ in their reliance on neuromodulatory and inhibitory mechanisms for cognitive function (*75–77*). The enhanced sensitivity observed in females may therefore reflect a greater dependence on GINIP-mediated signaling to maintain circuit stability. However, our results must be interpreted with caution because the limited number of animals per group when stratified by sex, and the lack of additional time points along the aging trajectory, preclude to definitely conclude if the observed differences between males and females are reflecting differences in net cognitive function and/or a different time course for the appearance of defects of equivalent magnitude.

In summary, our work identifies GINIP as a neuron-specific regulator of GPCR signaling that is essential for preserving cognitive function in the face of aging and neurodegenerative stress. By revealing that loss of GINIP compromises cognitive resilience and exacerbates AD-related dysfunction, our findings establish a prominent role for inhibitory neuromodulatory signaling in brain physiological and pathological processes that govern cognitive functions. More broadly, this work suggests that reinforcing such GPCR-mediated mechanisms of neuromodulation may represent a promising strategy to delay or mitigate cognitive deterioration in aging and AD.

## MATERIALS AND METHODS

### Mouse strains and colony maintenance

All animal experiments were carried out in agreement with the institutional guidelines provided by the Institutional Animal Care and Use Committee (IACUC) at Boston University (protocol PROTO201800460), per applicable laws and regulations. Mice were housed under standardized conditions with a 12-hour light/12-hour dark cycle (lights ON: 7:00 am), 22°C temperature, 55% humidity, and access to food and water *ad libitum*. Both male and female mice were assessed and analyzed together or stratified by sex as indicated in the figures. The number of animals is indicated in the figure legends. All mice were bred and maintained at the Boston University Animal Science Center.

Heterozygous mice bearing the reporter and null allele GINIP 1a (C57BL/6N-Atm1Brd/a Phf24tm1a(EUCOMM)Hmgu/BcmMmucd) were obtained from the Mutant Mouse Resource & Research Centers (MMRRC; Stock#037754-UCD). In the studies described here, homozygous GINIP +/+ and homozygous GINIP 1a/1a genotypes are referred to as GINIP WT and GINIP KO, respectively. Hemizygous 5xFAD mice (B6.Cg-Tg(APPSwFlLon,PSEN1*M146L*L286V)6799Vas/Mmjax) were obtained from the Jackson Laboratory (Stock#034848). 5xFAD mice overexpress the human APP with the Swedish (K670N, M671L), Florida (I716V) and London (V717I) mutations and the human Presenilin1 (*PS1*) gene with the M146L and L286V mutations (*51*). To obtain cohorts of animals for experiments assessing the impact of GINIP loss in aging mice, mice with the genotype GINIP 1a/+ were intercrossed to obtain littermates of the genotypes GINIP +/+ and GINIP 1a/1a that were compared in these experiments. To obtain cohorts of animals for experiments assessing the impact of GINIP loss in Alzheimer’s Disease, mice with the genotype GINIP 1a/+; 5xFAD/+ mice were first obtained by crossing GINIP 1a/1a males and 5xFAD/+ females. GINIP 1a/+; 5xFAD/+ mice were then bred with GINIP 1a/+ mice to obtain littermates of the four genotypes that were compared in these experiments: GINIP +/+; +/+, GINIP 1a/1a; +/+, GINIP +/+; 5xFAD/+ and GINIP 1a/1a; 5xFAD/+. After weaning at 3 weeks old, mice were housed together with littermates and allowed to grow until the ages desired for the behavioral assays or for the harvesting of tissues.

### Genotyping

Animal genotyping was carried out by PCR of genomic DNA extracted from tail clipping using a three-primer system as described previously (*37*). To distinguish between GINIP wild-type and 1a alleles, a forward primer targeting the intronic region between exons 5 and 6 (Fw.Intron5: TTAAAGTTGCACAACCCACTAGAAGC) and a forward primer targeting the gene trap cassette (Fw.1aTrap: GGGATCTCATGCTGGAGTTCTTCG) were used with a common reverse primer targeting the intronic region between exons 5 and 6 (Rv.Intron5: GAGCTGAGTGACTCTAGGGATGAACC) resulting in a 308 bp band for the wild-type allele and a 584 bp band for the 1a allele. For 5xFAD genotyping, we followed JAX protocol 31769 and used a common forward (Fw: 5’-ACCCCCATGTCAGAGTTCCT-3’, JAX primer #37598) along with a reverse primer to genotype the WT allele (Rev.WT: 5’-TATACAACCTTGGGGGATGG-3’, JAX primer #37599) or a reverse primer to genotype the transgene (Rev.FAD: 5’-CGGGCCTCTTCGCTATTAC-3’, JAX primer #27367) resulting in a 216 bp band for the wild-type allele and a 129 bp band for the transgene. Mice were genotyped at the time of weaning and re-genotyped at the end of behavioral studies.

### Behavioral studies for assessing age-dependent phenotypes in GINIP knock-out mice

Mice used for these experiments were transferred from Boston University Animal Science Center to the facilities associated with the Harvard Mouse Behavior Core. These animal studies were covered under the Harvard Medical Area Standing Committee on Animals (HMA IACUC Protocol #IS00002660). Experimental groups were the following: 3 months-old (3m-old) GINIP WT (homozygous GINIP +/+, n=9 males and n=10 females, age range 2-3 months-old), 3m-old GINIP KO (homozygous GINIP 1a/1a, n=10 males and n=10 females, age range 2-3 months-old), 1 year-old (1y-old) GINIP WT (homozygous GINIP +/+, n=11 males and n=14 females, age range 12-14 months-old), and 1 y-old GINIP KO (homozygous GINIP 1a/1a, n=11 males and n=12 females, age range 12-14 months-old). One week before behavioral tests, mice were handled every day by the experimenter to allow habituation. Each day, prior to begin the behavioral test, mice were familiarized with the testing room for at least 30 min to lower stress associated with novel environment. Unless otherwise indicated, behavioral assays were performed in a sound-proof room with low illumination (50 lux) to prevent inducing an anxiogenic environment. Noldus Ethovision software (v.14.0.1322, Wageningen, Netherlands) was used to video-tape, track, and analyze animal behavior. Experiments were carried out and analyzed double-blinded.

### Spatial novelty Y-maze (SNYM)

A clear Plexiglass Y-maze with three identical arms of 31 cm L (length) x 10 cm W (wide) x 20 cm H (height) was used from these experiments. During the spatial habituation phase, one arm of the apparatus was closed. Mice were placed facing the wall of the starting arm (bottom of the Y) and mice were allowed to explore the remaining space for 3 min. Mice were placed back to their cage and, after a 2-min retention delay, they were put back in the Y-maze, where the previously-closed (novel) arm had been opened. Mice were facing the wall of the starting arm and were allowed to freely explore the maze for 3 min. Time spent in the novel arm and distance travelled were quantified.

### Water T-maze (WTM)

A custom-made clear Plexiglass plus maze with three identical arms of 36 cm L x 10 cm W x 21 cm H (Plastic Craft, West Nyack, NY) with four arms (North [N], South [S], East [E], and West [W]) was used to evaluate spatial memory. At the start of the trial, one arm was blocked off with a divider so the mouse could choose one of the east and west arms to escape. Each arm of the T-maze was filled with room temperature water, made opaque with white non-toxic paint, to a depth of 13 cm. The platform, submerged by the water so that mice could not see it, was made of clear Plexiglass with dimensions 5 cm L x 5 cm W x 12 cm H for 3m-old experimental groups, or 6 cm L x 6 cm W x 12 cm H for 1y-old experimental groups).

For the assessment of spatial learning memory (**Fig. 1B, *top***), mice were tested for five consecutive days and had ten trials each day. The start position was alternated (N and S) in a semi-randomized order. For day 1 and alternate days, the start position was alternated in the following order: S, N, S, N, N, S, S, N, S, N. For day 2 and alternate days, the order was N, S, N, S, S, N, N, S, N, S. After a 10 min acclimation period in the testing room, mice were placed facing the wall of the starting arm and were allowed up to 60 seconds to find the escape platform. On each trial, mice were charged with errors if (1) they left the start arm and entered into the arm which did not contain the platform or (2) entered into the arm with the platform and left that arm without reaching 2/3^rd^ of that arm. If they were unable to find the platform, they were gently guided to the location and gently guided to the platform. Mice were allowed to stay on the platform for 10 s before being placed back into its holding cage. If a mouse was able to complete eight out of ten of training trials per day, it was scored as having met the criterion for that day. Acquisition criteria met and days to criterion were scored. Once all mice were able to reach daily criterion for two consecutive days, the entire cohort was moved into the assay for assessing the reversal of learning acquisition.

For the assessment of reversal spatial learning memory (**Fig. 1B**, *bottom*), the platform was switched to the opposite top arm of the T. Trials, scoring, and other procedures were as described for spatial learning memory. Once mice were able to reach daily criterion for two consecutive days, the assay was considered finished.

### Open field (OF)

Mice were placed in a square open-field arena made of clear Plexiglass (27.3 cm L x 27.3 cm W x 20.3 cm H; Med Associates Inc., Cat#ENV-510) equipped with infra-red photocells. White opaque Plexiglass screens were used to prevent mice in testing in the same room to see each other’s. Mice were allowed to freely explore the arena for 1 hour. The % time spent in center of arena and distance traveled were quantified for each mouse using a spontaneous activity chamber (MED Associates Inc., Cat# SG-506).

### Elevated plus maze (EPM)

Mice were placed in the center of an elevated plus maze (arms 6.2 x 75 cm, with side walls 20 cm high on the two closed arms, elevated 63 cm above the ground) and were allowed to freely explore the apparatus for 5 min. Time spent and number of entries in the open arms were quantified for each mouse.

### Contextual and cued fear conditioning (CCFC)

Mice were placed in a CCFC chambers (Med Associates Inc., Cat#VFC-008-LBP) placed inside sound-attenuating boxes with a ventilating fan, a light, a speaker (Med Associates Inc., sound generator Cat#ENV-230), and a micro compact super-vision CCD camera (KT&C Co, Cat#KPC-S500P1). In the conditioning training trial, mice were placed in the chamber for 2 min, after which a tone (80 dB) is applied for 30 s with a shock (0.5 mA) of 2 s. After a 2-minute delay, the tone is applied again for 30 s with a shock (0.5 mA) of 2 s. Mice were returned to their cages 30 s after the second shock. Twenty-four hours later, testing was conducted in two steps. To assess contextual fear conditioning (**Fig. S1**), mice were first placed in the same CCFC chamber for 5 min where the % of freezing time was quantified. To assess cued fear conditioning (**Fig. S1**), mice were later placed in a differently shaped CCFC chamber (altered context; Med Associates Inc., Cat#VFC-008-CWI). Mice were allowed to freely explore the chamber for 3 min, followed by a tone applied for 3 min with a similar intensity to the one applied in training session. The % of freezing time was quantified during the 3 min exploration time and during the 3 min with tone.

### Light-dark box (LDB)

Tests were carried out in a clear mouse open field chamber (43.2 cm L x 43.2 cm L x 30.5 cm H; Med Associates Inc., Cat#ENV-510) with a box made of opaque black plastic inserted (43.2 cm L x 21.6 cm W x 30.5 cm H; Med Associates Inc., Cat#ENV-511) that occupied half of the arena. The two compartment were connected by a small opening (7.5 cm x 8.5 cm). High illumination (1000 lux) conditions were used for the light box compartment, whereas little to no illumination (<5 lux) was detected in the dark box compartment. Mice were placed in the middle of the dark box compartment and monitored for 10-min test sessions. Time spent and number of entries in the light box compartment were quantified for each mouse using infrared photobeams and Activity Monitor software (Med Associates Inc., v. 7.06).

### Forced swim test (FST)

These tests were carried out in a 2 L-glass beaker (12-cm diameter, 30-cm heigh) filled with 1.4 L water at room temperature. Mice were placed in the center of the beaker and were left to swim for a 6-min session. The immobility time was quantified.

### Tail suspension test (TST)

These tests were carried out in a white acrylic box (30 cm L x 30 cm H x 30 cm H), with one open wall through which the animals could be video-taped. Mice were suspended by the tail using adhesive tape placed < 1 cm from the tip of the tail during a 6-min session. Immobility time was quantified.

### Comprehensive Lab Animal Monitoring System (CLAMS)

In the last week of the cohorts’ behavioral study, mice were subjected to the Comprehensive Lab Animal Monitoring System (CLAMS; Columbus Instrument, Columbus, OH). The animals were housed in individual cages for 72 hours and data were plotted in 1 hour bins over the 72 hours analysis period. Body weight, respiratory exchange ratio (RER), and food intake were quantified.

### Behavioral studies for assessing GINIP loss impact in Alzheimer’s Disease

The following behavioral studies took place at the Boston University Animal Science Center. Experimental groups were the following: GINIP WT; +/+ at 2m-old (n=11 males and n=12 females), 4m-old (n=15 males and n=13 females), or 6m-old (n=11 males and n=13 females), GINIP KO; +/+ at 2m-old (n=12 males and n=12 females), 4m-old (n=8 males and n=15 females), or 6m-old (n=10 males and n=12 females), GINIP WT; 5xFAD/+ at 2m-old (n=16 males and n=12 females), 4m-old (n=9 males and n=10 females), or 6m-old (n=17 males and n=13 females), and GINIP KO; 5xFAD/+ at 2m-old (n=10 males and n=12 females), 4m-old (n=16 males and n=11 females), or 6m-old (n=14 males and n=14 females). Mice grew without the presence of nestlets in order to prevent their habituation to nest shredding and building, thereby enabling the “*Nest building*” assay described below. One week before behavioral tests, mice were handled every day by the experimenter. Each day, prior to begin the behavioral test, mice were familiarized with the testing room for at least 30 min to lower stress associated with a novel environment. Unless otherwise indicated, behavioral assays were performed in a sound-proof room with low illumination (50 lux) to prevent inducing an anxiogenic environment. All experiments were video-recorded. Ethotrack software (v. 3.11.0., Innovation Net) was used to track and analyze animal behavior in the open field and spatial novelty T-maze while one single experimenter analyzed and quantified object recognition, object location test, marble burying and nest building. All experiments were carried out and analyzed double-blinded.

### Open field (OF)

Mice were placed in an open-field arena made of white corrugated plastic (50.8 cm L x 38.1 cm W x 29.9 cm H) for 10 min. The % time spent in center or in periphery of arena and distance traveled were quantified.

### Novel object recognition (NOR)

This assay was performed as previously described with some modifications (*78*). Spatial and contextual cues in the testing room were readily available to allow the mice to orient themselves. Objects were visually and tactually distinct (3 cm W x 3 cm L x 6 cm H), such as a plastic multicolored dice tower or plastic Lego^®^ toys in different 3D shapes, glued together with sticky-tack to not affect mice smell. Mice were allowed to freely explore the arena for 10 min for habituation, as described above in “*Open field (OF)*’. Twenty-four hours later, mice were subjected to a 5-minute training session with two similar objects (dice tower) located at opposite sides (left vs right) of the same end of the arena. Mice were then returned to their home cage. To assess short-term (ST) memory (**Fig. 3B**), mice had a 4-hour retention interval before subjecting them again to a 5-min test session in which the object located at the top right of the arena was replaced by a different object (Lego^®^ toy). To assess long-term (LT) memory (**Fig. 3C**), mice had a 24-hour retention interval before subjecting them to another 5-min test session in which the previously replaced object was replaced again by a novel object (Lego^®^ toy in a different 3D shape). Exploration times (nose in contact or sniffing at less than 1 cm) of both familiar and novel objects were quantified. Mice with a total exploration time of both objects inferior to 3 seconds were excluded. To evaluate mice memory, we calculated their discrimination index (DI), which reflects the preferential exploration allocated to a novel item as compared to a familiar one in comparison to their total exploration time. Discrimination indexes were calculated using the following formula:

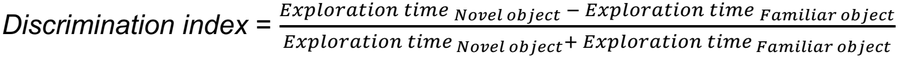

### Object location test (OLT)

Twenty-four hours after the NOR, mice were subjected to a 5-min test session in which the previously replaced object was moved to the opposite end of the same side of the arena. Exploration times (nose in contact or sniffing at less than 1 cm) were quantified. Mice with a total exploration time of both objects inferior to 3 seconds were excluded. Discrimination indexes were calculated as described above in ‘*Novel object recognition (NOR)*’.

### Spatial novelty T-maze (SNTM)

A white opaque Plexiglass T-maze with three identical arms of 10 cm W x 30 cm L x 20 cm H was used from these experiments (Maze Engineers, Skoki, IL). During the spatial habituation phase, one arm of the apparatus was closed. Mice were placed facing the wall of the starting arm (bottom of the T) and mice were allowed to explore the remaining space for 5 min. Mice were placed back to their cage and, after a 5-min retention delay, the previously-closed (novel) arm was opened. Mice were put back in the T-maze facing the wall of the starting arm and were allowed to freely explore the maze for 5 min. The time spent in the novel arm and the number of entries in the novel arm were quantified.

### Marble burying

A plastic cage (23.4 cm W x 37.3 cm L x14.0 cm H) was filled with 6 cm of bedding, and 18 blue opaque marbles were placed on top (6 rows with 3 marbles each). Each mouse was placed in an individual testing cage and was left with the marbles for 30 min. After this time, the number of buried marbles was counted. A marble was considered buried when at least two-thirds of the marble was covered with bedding, as previously described **REF**. Experiments were performed in a room with high illumination (1000 lux).

### Nest building

Mice were placed in individual cages with 3 g of unshredded nestlet material (Ancare, Cat#NES3600, 5 cm x 5 cm). The next morning, nest quality was scored using a 5-point nest-rating scale, as previously described (*79*).

### Apathy composite score

We calculated z-scores for nest building and marble burying for each mouse relative to the mean and standard deviation (SD) of same-age wild-type controls as described previously (*58*). We used the GINIP WT; +/+ group as reference in each time point. To calculate the composite score of apathy-like behavior of each mouse, we averaged the z-score of marble burying and nest building which were determined with the following formulas:

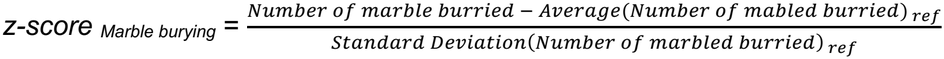

and

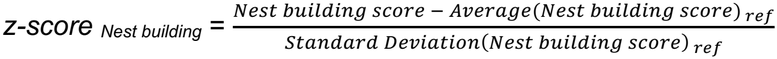

### Mouse brain isolation and dissection for immunoblotting

Mice were anesthetized and perfused transcardiacally with cold PBS in accordance with national and institutional guidelines. Brains were rapidly removed from the skull, and the cerebrum was detached from other brain regions under a stereomicroscope by removal of the olfactory bulb and cerebellum. The cortex was dissected out with forceps, and the hippocampus microdissected from the striatum. Both isolated cortices and hippocampi were frozen on an aluminum ice box at -20 °C and were then stored at -80 °C. Frozen brain hemisphere cortices were lysed in 500 µl of a modified RIPA buffer (20 mM Tris-HCl pH 7.4, 150 mM NaCl, 1% (v/v) Nonidet P-40, 1% (w/v) sodium deoxycholate, 0.1% (w/v) SDS, 0.1% (v/v) Triton X-100 supplemented with SigmaFAST protease inhibitor mixture [Millipore Sigma, Cat#S8830]) by grinding using tissue homogenizer (Fisherbrand, Cat#15340167) on ice. An equivalent procedure was followed for hippocampi, except that the volume of lysis buffer was 100 µl per hippocampus. Lysates were cleared by centrifugation at 14,000 x *g* for 10 min at 4 °C twice, and quantified by Bradford (Bio-Rad, Cat#5000205), before aliquoting and storage at -80 °C. Proteins were separated and analyzed as described in the section “*Protein electrophoresis and immunoblotting*”.

### Immunofluorescence on mouse brain slices

Mice were anesthetized and transcardiacally perfused with 4% paraformaldehyde (PFA). Brains were rapidly removed from the skull and post-fixed by immersion in a solution of 4% PFA for at least 3 hours. Brains were then submerged in cryo-embedding medium (OCT) (ThermoFisher, Cat#23730571), and frozen in dry-ice prior to storage of the OCT tissue blocks at -80 °C. Blocks were equilibrated to -20 °C and coronal slices were sectioned in a HM 550 VP cryostat microtome (MICROM GmbH, Cat#956444). Thirty µm sections were stored as unstained free-floating slices kept in 24-well plates filled with cryoprotectant solution (PBS, 10% glycerol, 0.05% NaN_3_) at 4 °C.

For immunostaining of 5xFAD mice brain slices (**Figs. 5, 6**), all steps were carried out at room temperature unless otherwise indicated. Brain slices were washed with PBS once for 10 min, mounted on Superfrost Plus slides (ThermoFisher, Cat#22037246), and let to dry overnight in the dark. Slides were then incubated in 4% PFA for 15 min. After two washes with PBS, brain slices were permeabilized for 30 min with 100 µl PBS-T (0.25% (v/v) Triton X-100 in PBS). Slides were incubated in blocking buffer (5% (w/v) Bovine Serum Albumin (BSA), 5% (v/v) goat serum, 0.1% (v/v) Triton X-100 in PBS) for 1 hour, followed by incubation with 100 µl of the following primary antibodies diluted in the same blocking buffer (dilution factors in parenthesis): mouse Aβ 6E10, Biolegend Cat#8030004 (1:400); rabbit Iba1, Wako Cat#019-19741 (1:400); chicken GFAP, Aves Cat#AB_2313547 (1:400). After overnight incubation at 4 °C in a humidified chamber, slides were washed three times with PBS for 10 min, followed by incubation with 100 µl of secondary antibodies diluted in blocking buffer containing (dilution factors in parenthesis): goat anti-mouse Alexa Fluor 488, Life Technologies Cat#A11017 (1:400); goat anti-rabbit Alexa Fluor 594, Life Technologies Cat#A11072 (1:800); goat anti-chicken Alexa Fluor 647, Life Technologies Cat#A21449 (1:800). After incubation for 1 hour, slides were washed three times with PBS for 10 min, followed by staining with DAPI (1:10,000) for 5 min. After a single wash with PBS, slides were covered with mounting media (ProLong Diamond Antifade, Cat# P36970) and sealed with rectangular coverslips before curing overnight.

For the assessment of amyloid plaque formation in +/+ mice (**Figs. S7, S8, S9**), brain slices were prepared and processed as above, except that Thioflavin S (Thios S, Sigma Aldrich, Cat #T1892) was used instead of the mouse Aβ 6E10 antibody to detect endogenous amyloid plaques. After three PBS washes following the secondary antibody incubation for the detection of GFAP and Iba1, the slides were washed sequentially in 70% and 80% (v/v) ethanol, one minute each, at room temperature. Brain slices were then incubated in 0.1% (w/v) ThioS solubilized in 80% (v/v) ethanol for 10 min, followed by sequential washes of 5 min in 80% and 70% (v/v) ethanol for a total of 30 min. The slides were then washed three times for 5 min with PBS, followed by staining with DAPI (1:10,000) in PBS for 5 min. After a single PBS wash, slides were covered with mounting media and sealed with rectangular coverslips before curing overnight at room temperature.

Wide-field microscopy imaging was performed at room temperature with a Zeiss Axio Scan Z1 microscope equipped with a digital camera (Hamamatsu Photonics, Cat#C10600/ORCA-R2). Images were taken with a 20x objective (NA = 0.8; working distance = 0.55 mm) using ZEN software. Two regions were quantified— i.e., the dorsal hippocampus and the parahippocampal isocortex (Bregma 1.5 ± 0.5 mm).

### Protein electrophoresis and immunoblotting

Proteins from lysates described in other sections were separated by SDS-PAGE and transferred to PVDF membranes (EMD Millipore, Cat#IPFL00010), which were blocked for 1 hour at room temperature with 5% (w/v) nonfat dry milk in Tris Buffered Saline (TBS; 20 mM Tris-HCl and 150 mM NaCl), followed by overnight incubation at room temperature with the following primary antibodies diluted in 2.5% (w/v) nonfat dry milk in TBS supplemented with 0.1% (w/v) Tween-20 (TBS-T) and 0.05% (w/v) sodium azide (species, source, and dilution indicated in parenthesis): GINIP (goat, Santa Cruz Biotechnology Cat#sc-247284, 1:1000); Tuj1 (mouse, DSHB Cat#AB_528497, 1:1000); GFAP (chicken, Aves Cat#AB_2313547, 1:1000); Iba1 (rabbit, Invitrogen Cat#PA5-21274, 1:1000); Aβ 6E10 (mouse, Biolegend Cat#803004, 1:1000); NeuN (mouse, Millipore Sigma Cat#MAB377, 1:1000). After four washes of 10 min at room temperature with TBS-T, membranes were incubated for 1 hour at room temperatures with the following secondary antibodies diluted 1:10,000 in 2.5% (w/v) nonfat dry milk in TBS-T (species and source in parenthesis): goat anti-rabbit Alexa Fluor 680, ThermoFisher Cat#A21077 (1:10,000); goat anti-mouse Alexa Fluor 680, ThermoFisher Cat#A21058 (1:10,000); goat anti-mouse IRDye 800, LI-COR Cat#926-32210 (1:10,000); goat anti-rabbit DyLight 800, ThermoFisher Cat#35571 (1:10,000), donkey anti-goat IRDye 680, LI-COR Cat# 926-68074 (1:10,000), donkey anti-chicken IRDye 680, LI-COR, Cat# 926-68075 (1:10,000). After four washes of 10 min at room temperature with TBS-T and one wash of 30 min at room temperature with TBS, infrared imaging of immunoblots was performed according to manufacturer’s recommendations using an Odyssey CLx infrared imaging system (LI-COR Biosciences). Images were processed using Image Studio software (LI-COR), and assembled for presentation using Photoshop and Illustrator software (Adobe).

### Quantification and statistical analysis

For experiments using animals, the number of animals per genotype and per sex is specified in “*Behavioral studies for assessing age-dependent phenotypes in GINIP knock-out mice*” and “*Behavioral studies for assessing GINIP loss impact in Alzheimer’s Disease*”. For experiments displaying pooled data, individual data points and/or mean ± S.E.M (Standard error of the mean) is depicted. Statistical details including statistical tests, value of n, and defined confidence intervals based on p-values for all experiments are indicated in the figure legend for each panel. For other types of experiments, like immunoblotting, one representative result is presented. All statistical tests were calculated in GraphPad Prism 9. A Student’s *t*-test was used in cases where two conditions were compared. One-way ANOVA with correction for multiple comparisons using Tukey post-hoc analysis was used in cases where 3 or more conditions were compared. In the case where differences in quantitative variables for two independent variables were compared a two-way ANOVA was used without correction for multiple comparisons using Holm-Šídák test.

## ACKNOWLEDGMENTS

This work was primarily supported by NIH grant R01NS117101 (to M.G.-M). S.K. was supported by a Barry Goldwater Scholarship and Excellence in Education Foundation, and S.S.S was supported by an International Fellowship from the American Association of University Women. We thank Dr. Venetia Zachariou (Boston University) and members of the Garcia-Marcos laboratory for reading a draft of this manuscript and providing feedback.

## AUTHOR CONTRIBUTIONS

C.E.P, J.-C.P., C.D.S., Z.Z., S.K, and C.L. conducted experiments. C.E.P, J.-C.P., C.D.S., Z.Z., S.S.S., C.L., H.Y., B.J.C., and M.G.-M. designed experiments and analyzed data. C.E.P. and M.G.-M. wrote the manuscript with input from all authors. M.G.-M. conceived and supervised the project.

## DATA AND MATERIALS AVAILABILITY

All other data needed to evaluate the conclusions in the paper are present in the paper or the Supplementary Materials.

## ETHICS DECLARATION

All animal experiments were carried out in agreement with the institutional guidelines provided by the Institutional Animal Care and Use Committee (IACUC) at Boston University (protocol PROTO201800460), or by Harvard Medical Area Standing Committee on Animals (HMA IACUC Protocol #IS00002660), per applicable laws and regulations.

