## Supplementary material for "GINIP, a regulator of GPCR neuromodulation, protects against cognitive decline in aging and in Alzheimer’s Disease": Fig. S


Content (9 figures)


Figure s1

Figure s2

Figure s3

Figure s4

Figure s5

Figure s6

Figure s7

Figure s8

Figure s9

### FIGURE S1

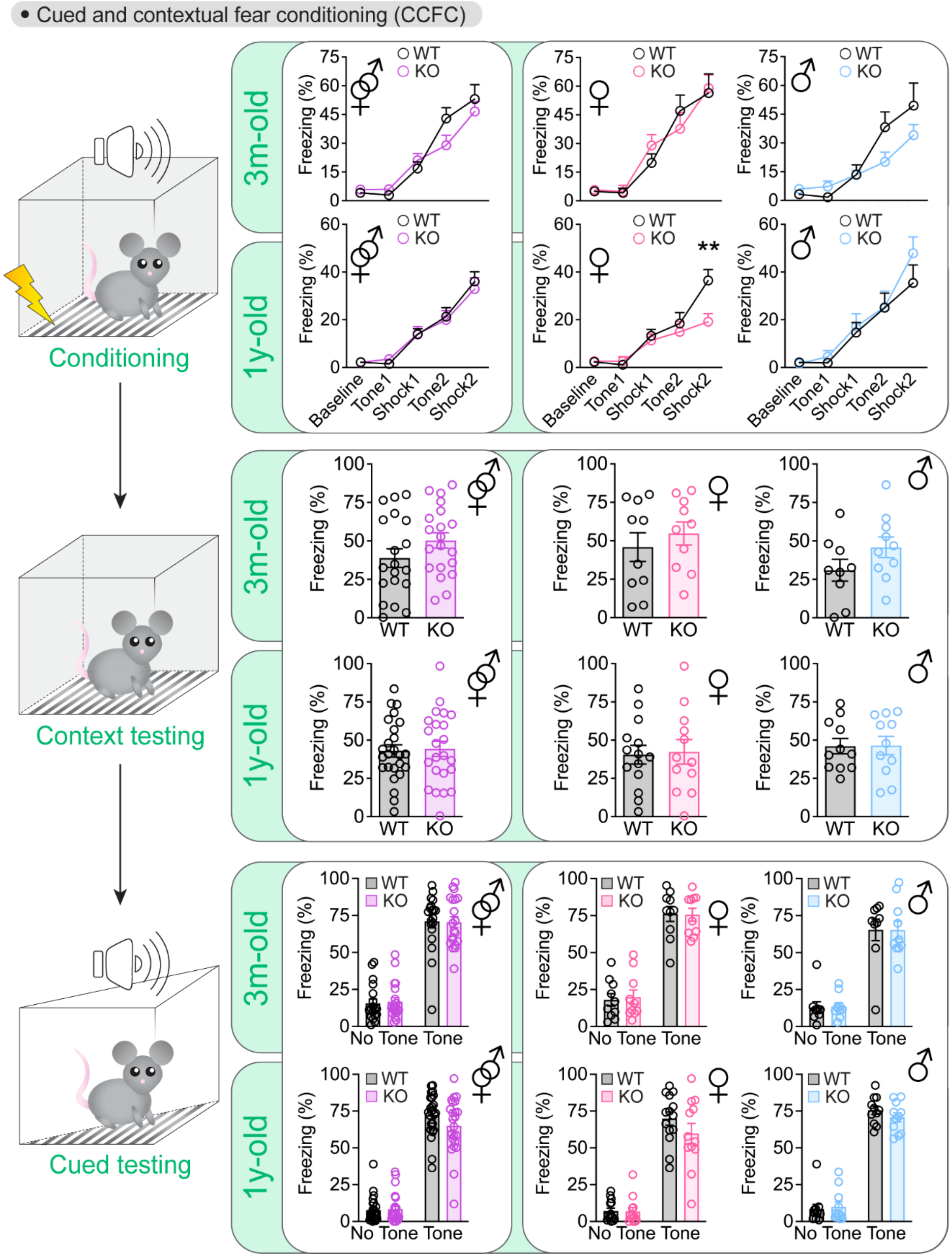



**Figure S1. Loss of GINIP does not alter long-term associative fear learning and memory.**

Long-term associative fear learning and memory was assessed in the contextual and cued fear conditioning (CCFC) paradigm (*left diagrams*). Conditioning, contextual, and cued phases of the assay are shown in the top, middle, and bottom, respectively, for 3m-old and 1y-old mice. Graphs on the left correspond to males and females together, whereas graphs on the middle and the right correspond to females alone and males alone, respectively. Mean ± SEM, n= 9-14 mice per genotype and sex (see *Methods* for exact group numbers), **$p < 0.01$, unpaired *t*-test.

FIGURE S2

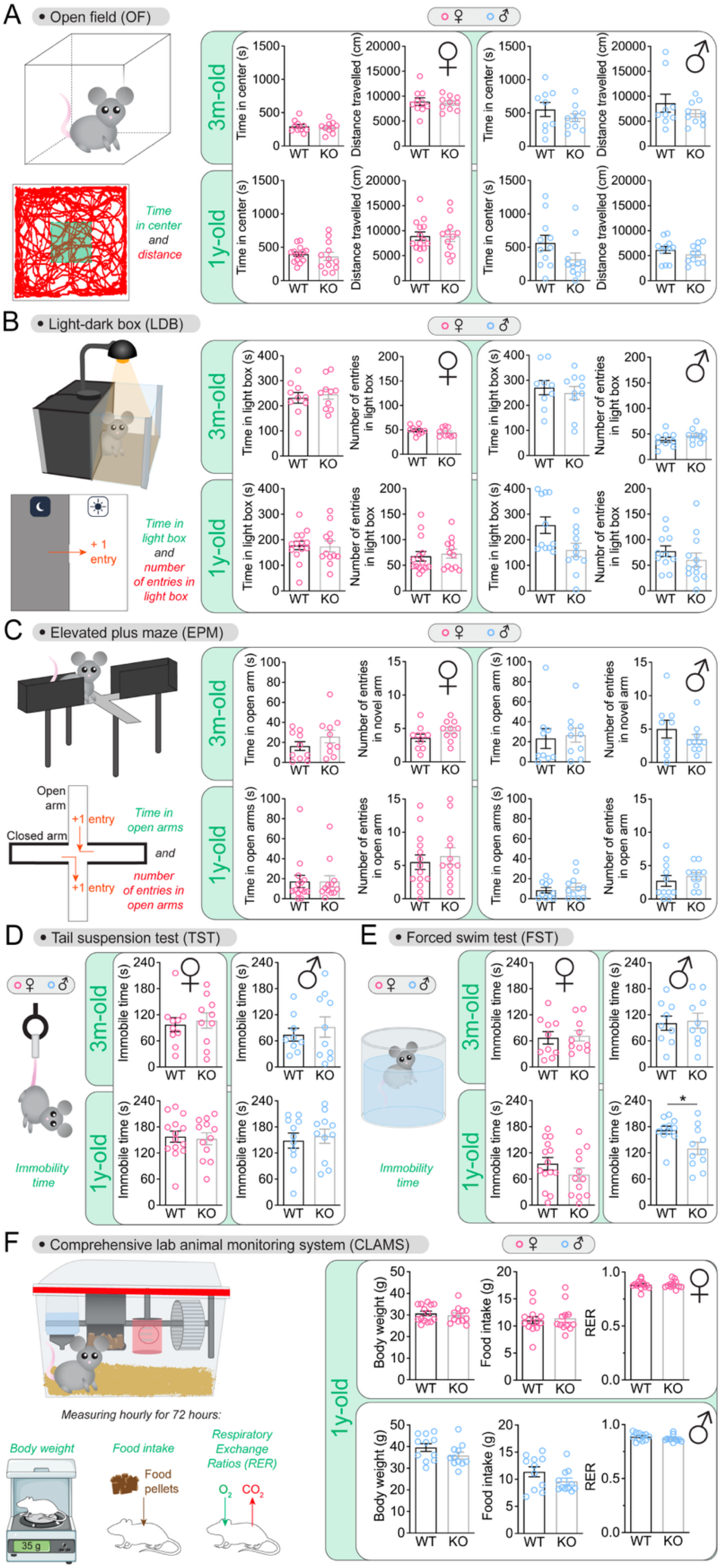


**Figure S2. Loss of GINIP does not alter affective- and stress-related behaviors in either female or male mice.**

**(A)** Loss of GINIP does not alter locomotion or anxiety-like behaviors as assessed by the open field (OF) paradigm.

**(B** and **C)** Loss of GINIP does not alter unconditioned anxiety behaviors as assessed by the light-dark box (LDB) paradigm in (**B**) and the elevated plus maze (EPM) paradigm in (**C**).

**(D** and **E)** Loss of GINIP does not alter stress-responsiveness as assessed with by the tail suspension test (TST) in (**D**) and the forced swim test (FST) in (**E**).

**(F)** Loss of GINIP does not alter metabolism readouts is 1y-old mice. Mouse metabolic parameters were assessed with the comprehensive lab animal monitoring system (CLAMS).

Pink symbols correspond to females alone and blue symbols correspond to males alone. Mean ± SEM, n= 9-14 mice per genotype and sex (see *Methods* for exact group numbers). $*p < 0.05$, unpaired *t*-test. No significant differences ($p > 0.05$, unpaired *t*-test) were observed between GINIP WT and GINIP KO mice for any of the assays

### FIGURE S3

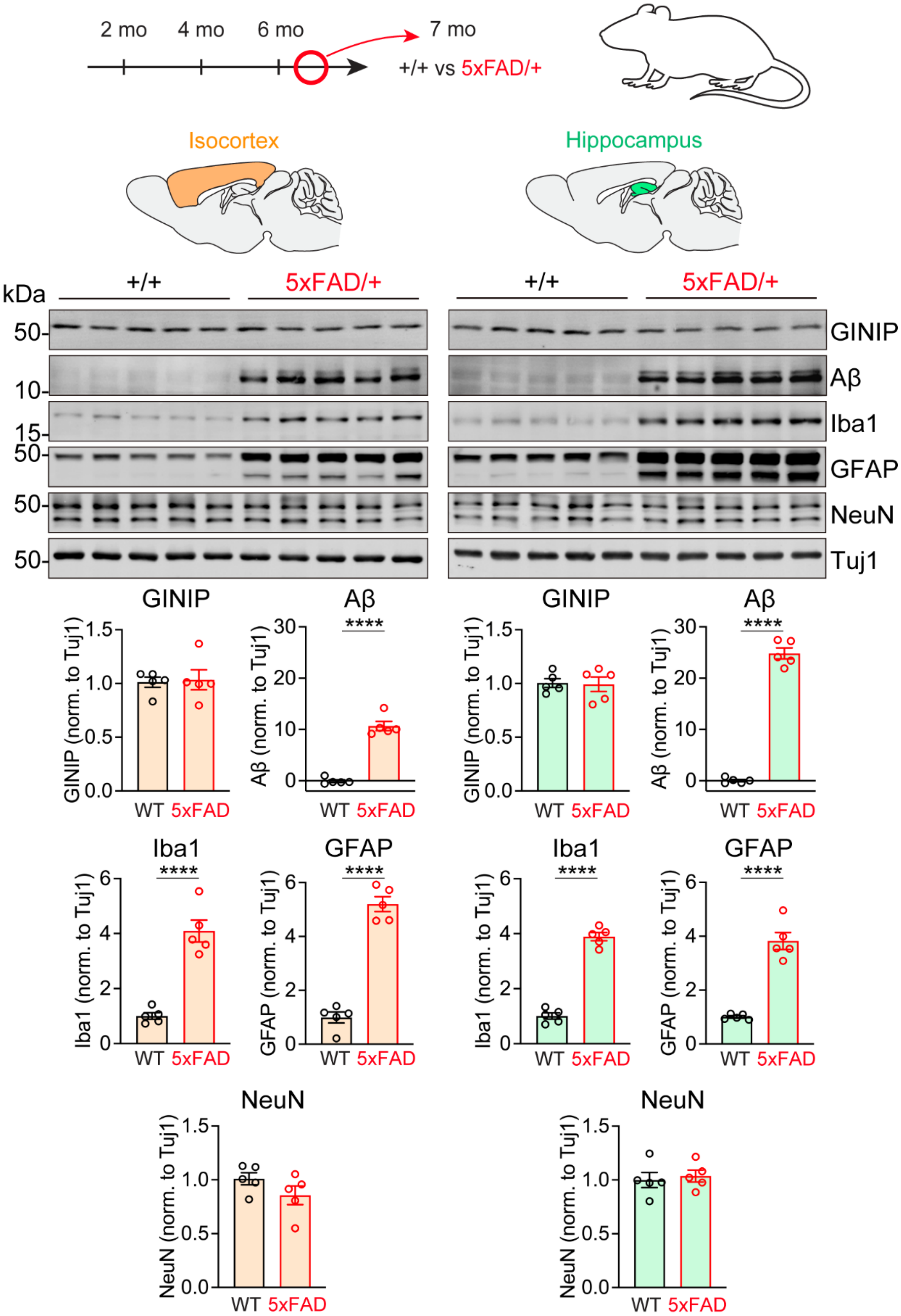



**Figure S3. GINIP protein abundance in the isocortex or in the hippocampus is not altered in the 5xFAD background.**

The isocortex and hippocampus from wild-type (+/+) and 5xFAD (5xFAD/+) mice were analyzed by immunoblotting (IB) with the indicated antibodies. Images of representative immunoblots are on the top and protein band intensity (normalized to +/+) quantifications are in the graphs on the bottom. Mean ± SEM, n= 5 mice per genotype, ****$p < 0.0001$, unpaired *t*-test.

### FIGURE S4

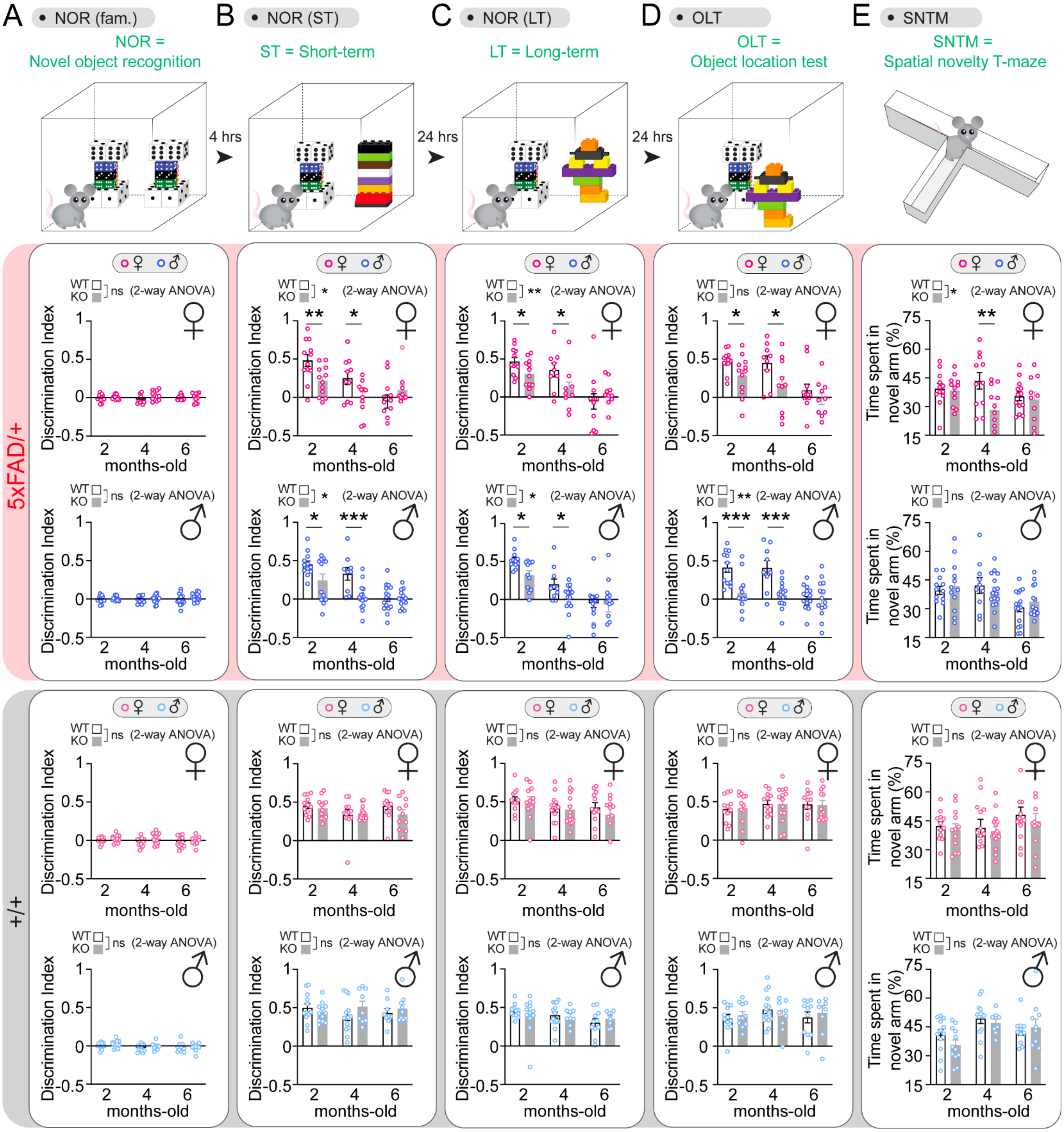


**Figure S4. Loss of GINIP accelerates learning and memory defects in both female and male 5xFAD mice.**

**(A, B,** and **C)** Loss of GINIP accelerates recognition memory defects in 5xFAD mice (5xFAD/+, top pair of rows of graphs), but has no effect on recognition memory in non-AD mice (+/+, bottom pair of rows of graphs). Recognition memory behaviors (short-term in **(B)** and long-term in **(C)**) were assessed using the novel object recognition (NOR) paradigm after familiarization in **(A)**.

**(D)** Loss of GINIP accelerates spatial memory defects in 5xFAD mice (5xFAD/+, top two graphs), but has no effect on recognition memory in non-AD mice (+/+, bottom two graphs). Spatial memory (long-term) was assessed using the object location test (OLT) paradigm.

**(E)** Loss of GINIP accelerates working memory defects in 5xFAD mice (5xFAD/+, top two graphs), but has no effect on recognition memory in non-AD mice (+/+, bottom two graphs). Working memory (short-term) was assessed using the spatial novelty T-maze (SNTM) paradigm.

Graphs on the top and the bottom correspond to females alone and males alone, respectively. Mean ± SEM, n= 8-17 mice per genotype and sex (see *Methods* for exact group numbers), ns non-significant, *$p < 0.05$, **$p < 0.01$, ***$p < 0.001$, two-way ANOVA for genotype x months, with multiple comparisons at each month using Holm-Šídák test.

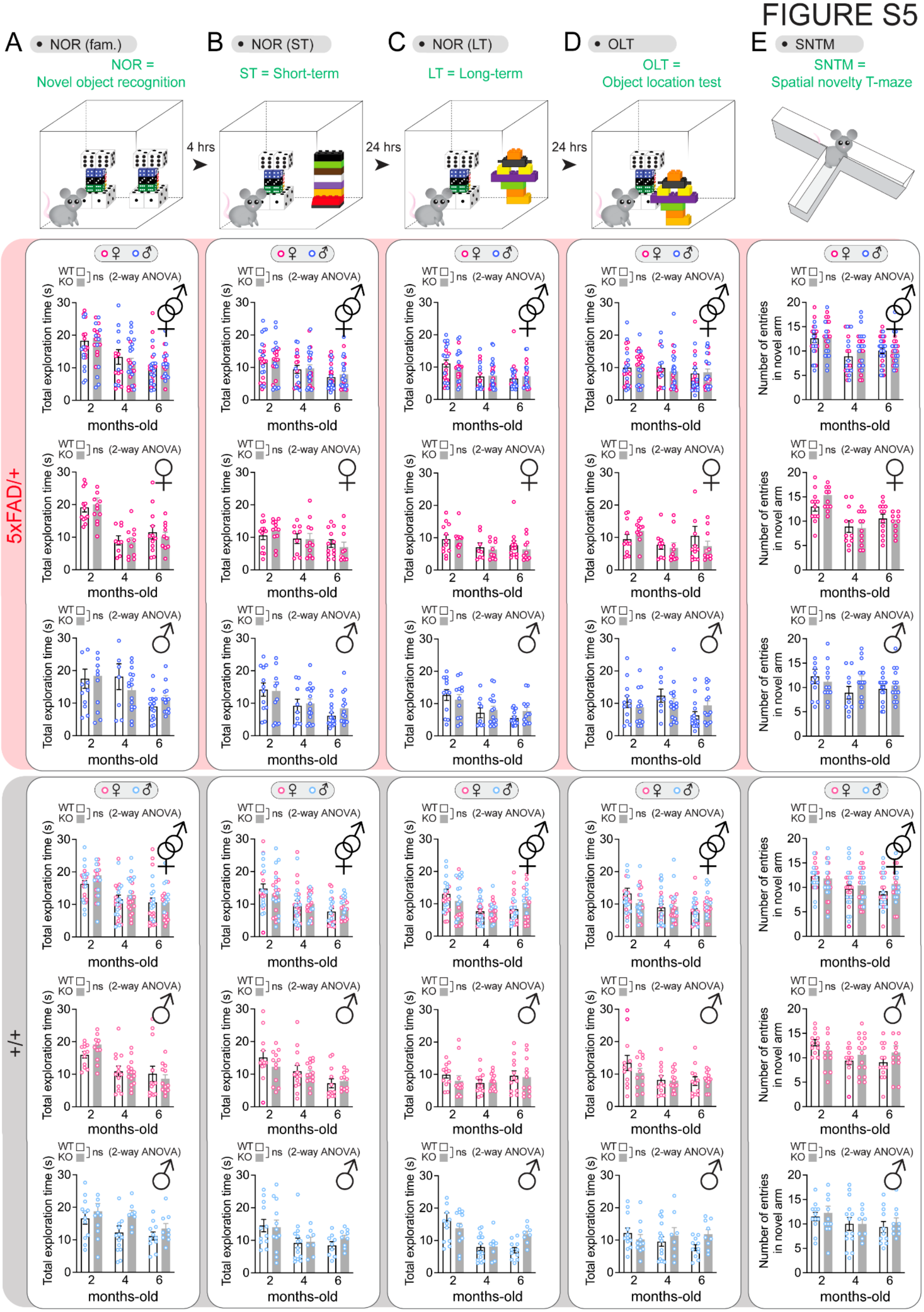


**Figure S5. Loss of GINIP does not alter exploration time in 5xFAD mice.**

**(A, B, C,** and **D)** Loss of GINIP does not alter objects exploration time in either 5xFAD mice (5xFAD/+, top rows of graphs) or in non-AD mice (+/+, bottom rows of graphs). Objects exploration time was assessed in the indicated behavioral paradigms.

**(E)** Loss of GINIP does not alter arena exploration time in either 5xFAD mice (5xFAD/+, top three graphs), or in non-AD mice (+/+, bottom three graphs). Arena exploration time was assessed in the spatial novelty T-maze (SNTM) paradigm.

Graphs on the top, middle, and the bottom correspond to females and males together, females alone, and males alone, respectively. Mean ± SEM, n= 8-17 mice per genotype and sex (see *Methods* for exact group numbers), ns non-significant, two-way ANOVA for genotype x months, with multiple comparisons at each month using Holm-Šídák test.

### FIGURE S6

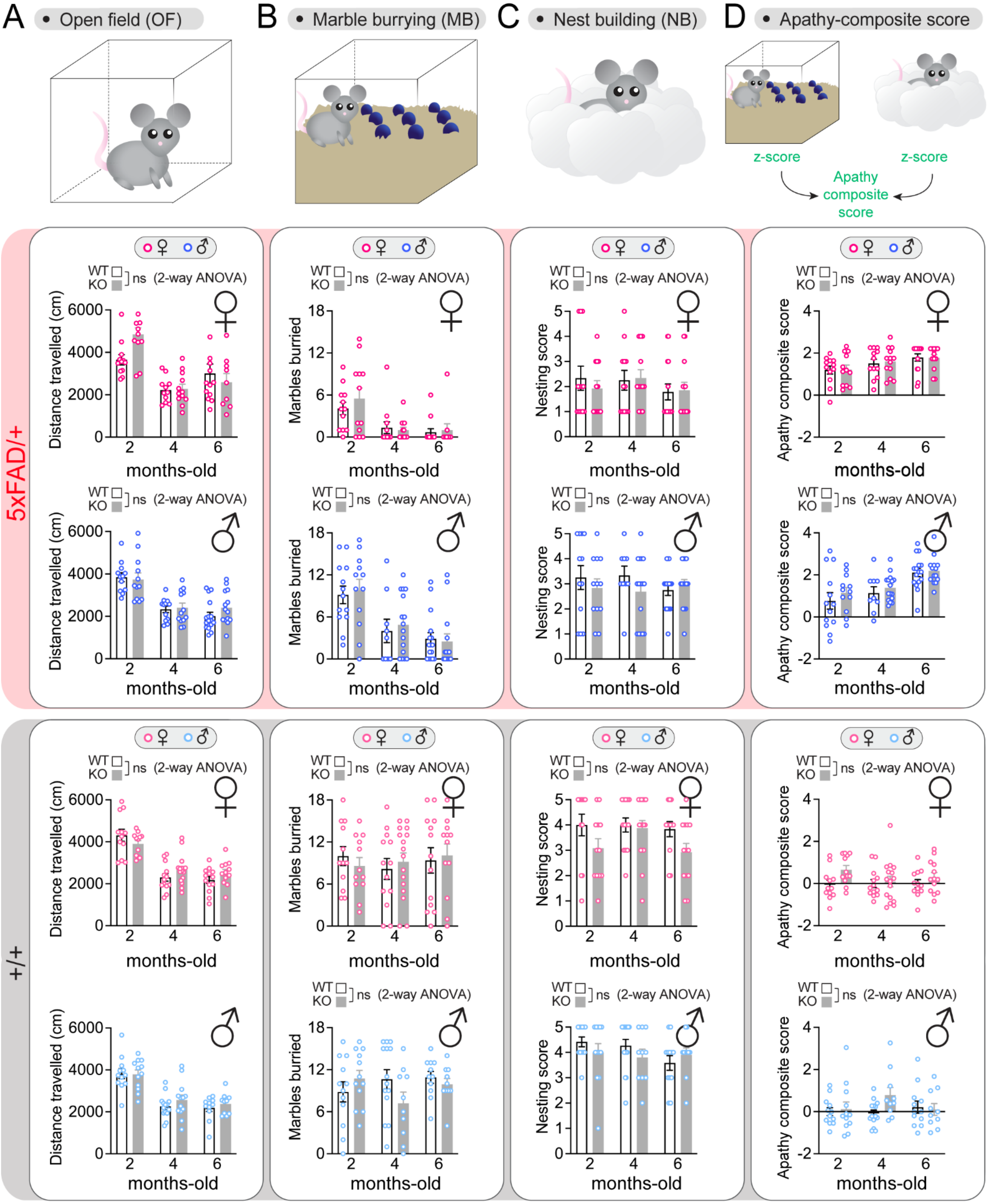



**Figure S6. Loss of GINIP does not affect locomotion and apathy-like behaviors in 5xFAD mice.**

**(A)** Loss of GINIP does not alter locomotion in either 5xFAD mice (5xFAD/+, top rows of graphs) or in non-AD mice (+/+, bottom rows of graphs). Locomotion was assessed in the open field (OF) paradigm.

**(B, C,** and **D)** Loss of GINIP does not alter apathy-like behaviors in either 5xFAD mice (5xFAD/+, top row of graphs) or in non-AD mice (+/+, bottom row of graphs). Apathy-like behavior was assessed with the marble burying (MB) in (**B**) and with the nest building (NB) in (**C**). Apathy-composite score was calculated from the z-score of MB and NB in (**D**).

Graphs on the top and the bottom correspond to females alone and males alone, respectively. Mean ± SEM, n= 8-17 mice per genotype and sex (see *Methods* for exact group numbers), ns non-significant, two-way ANOVA for genotype x months, with multiple comparisons at each month using Holm-Šídák test.

### FIGURE S7

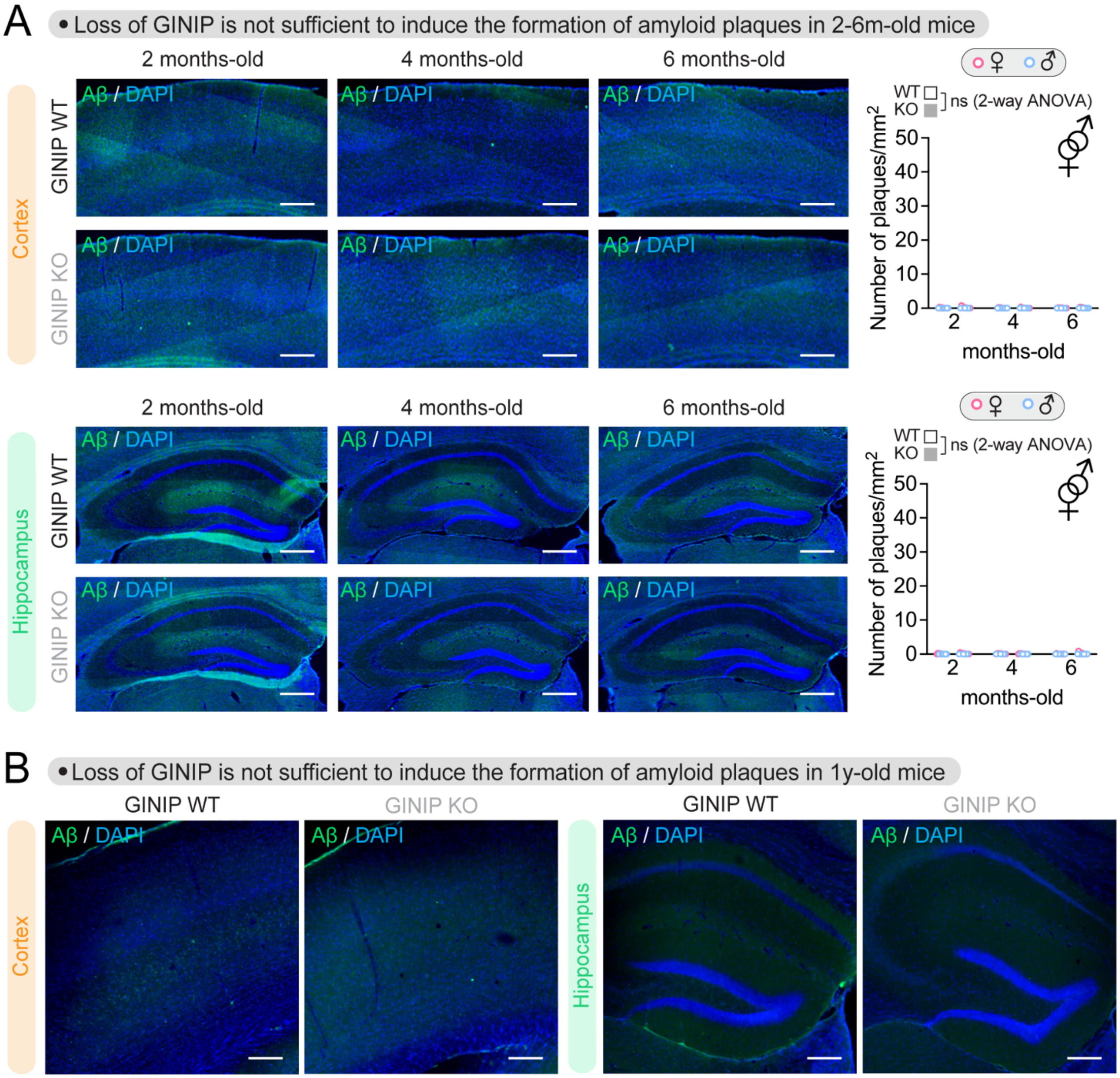


**Figure S7. Loss of GINIP does not lead to amyloidogenesis in a non-AD background.**

**(A)** *Left*, loss of GINIP does not lead to amyloid plaque formation in either the cortex (*top*) or the hippocampus (*bottom*) of wild-type, non-AD mice. Brain slices from GINIP WT and GINIP KO mice in a non-AD, wild-type background were stained for Aβ plaques. All scale bars represent 200 μm. *Right*, quantification of the amyloid plaques in the cortex (*top*) and the hippocampus (*bottom*). Graphs correspond to males and females together. Mean ± SEM, n= 5 mice per genotype and sex, ns non-significant, two-way ANOVA for genotype x months, with multiple comparisons at each months using Holm-Šídák test.

**(B)** loss of GINIP does not lead to amyloid plaque formation in either the cortex (*left*) or the hippocampus (*right*) of 1y-old wild-type mice. Brain slices from GINIP WT and GINIP KO mice with wild-type background were stained for Aβ plaques. All scale bars represent 100 μm. Representative image from n= 5 mice per genotype and sex.

### FIGURE S8

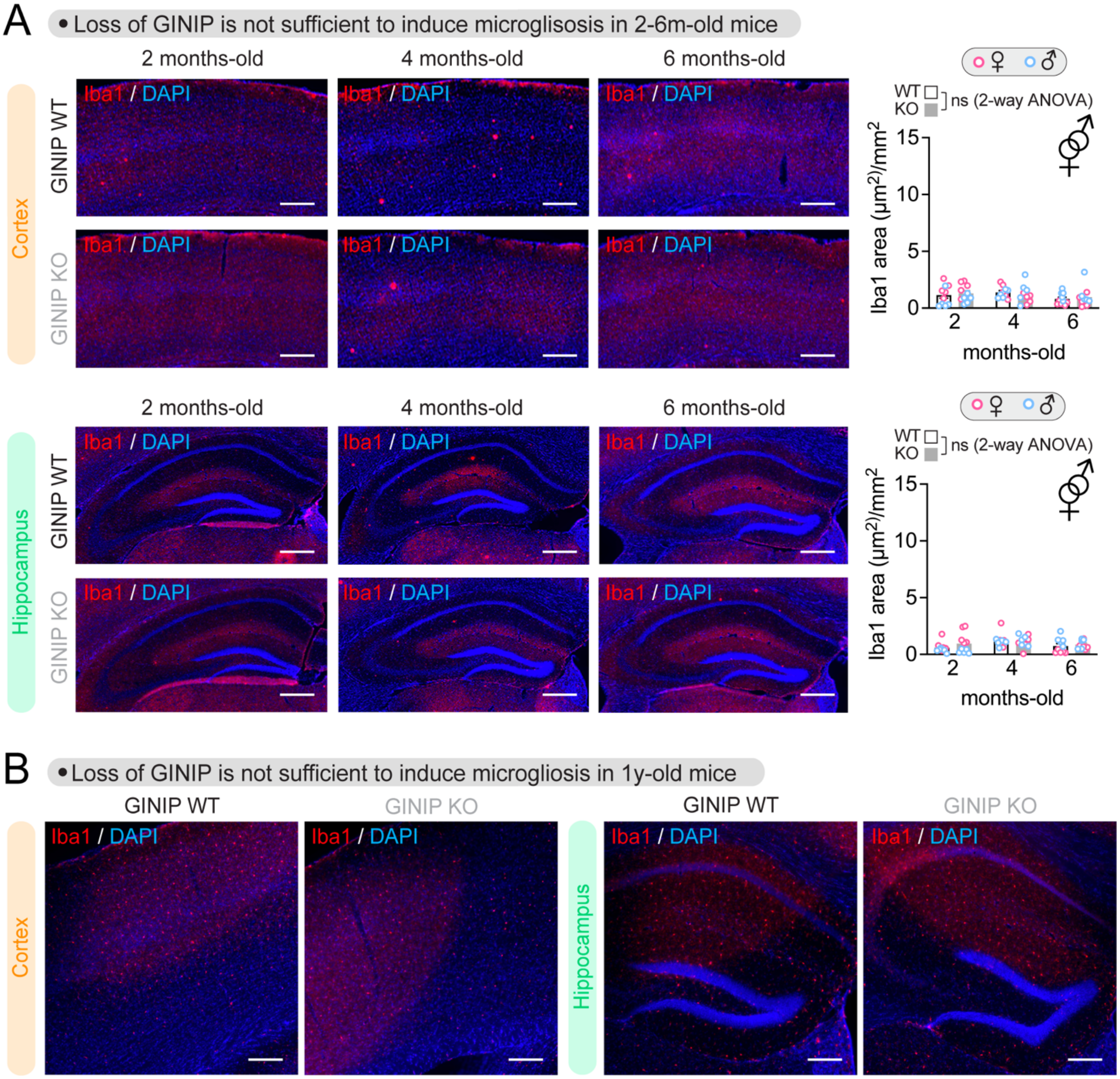


**Figure S8. Loss of GINIP does not lead to microgliosis in a non-AD background.**

**(A)** *Left*, loss of GINIP does not lead to microgliosis in either the cortex (*top*) or the hippocampus (*bottom*) of non-AD, wild-type mice. Brain slices from GINIP WT and GINIP KO mice with wild-type background were stained for Iba1. All scale bars represent 200 µm. *Right*, quantification of the area of the microglial staining in the cortex (*top*) and the hippocampus (*bottom*). Graphs correspond to males and females together. Mean ± SEM, n= 5 mice per genotype and sex, ns non-significant, two-way ANOVA for genotype x months, with multiple comparisons at each months using Holm-Šídák test.

**(B)** loss of GINIP does not lead to microgliosis in either the cortex (*left*) or the hippocampus (*right*) of 1y-old non-AD, wild-type mice. Brain slices from GINIP WT and GINIP KO mice with wild-type background were stained for Iba1. All scale bars represent 100 µm. Representative image from n= 5 mice per genotype and sex.

### FIGURE S9

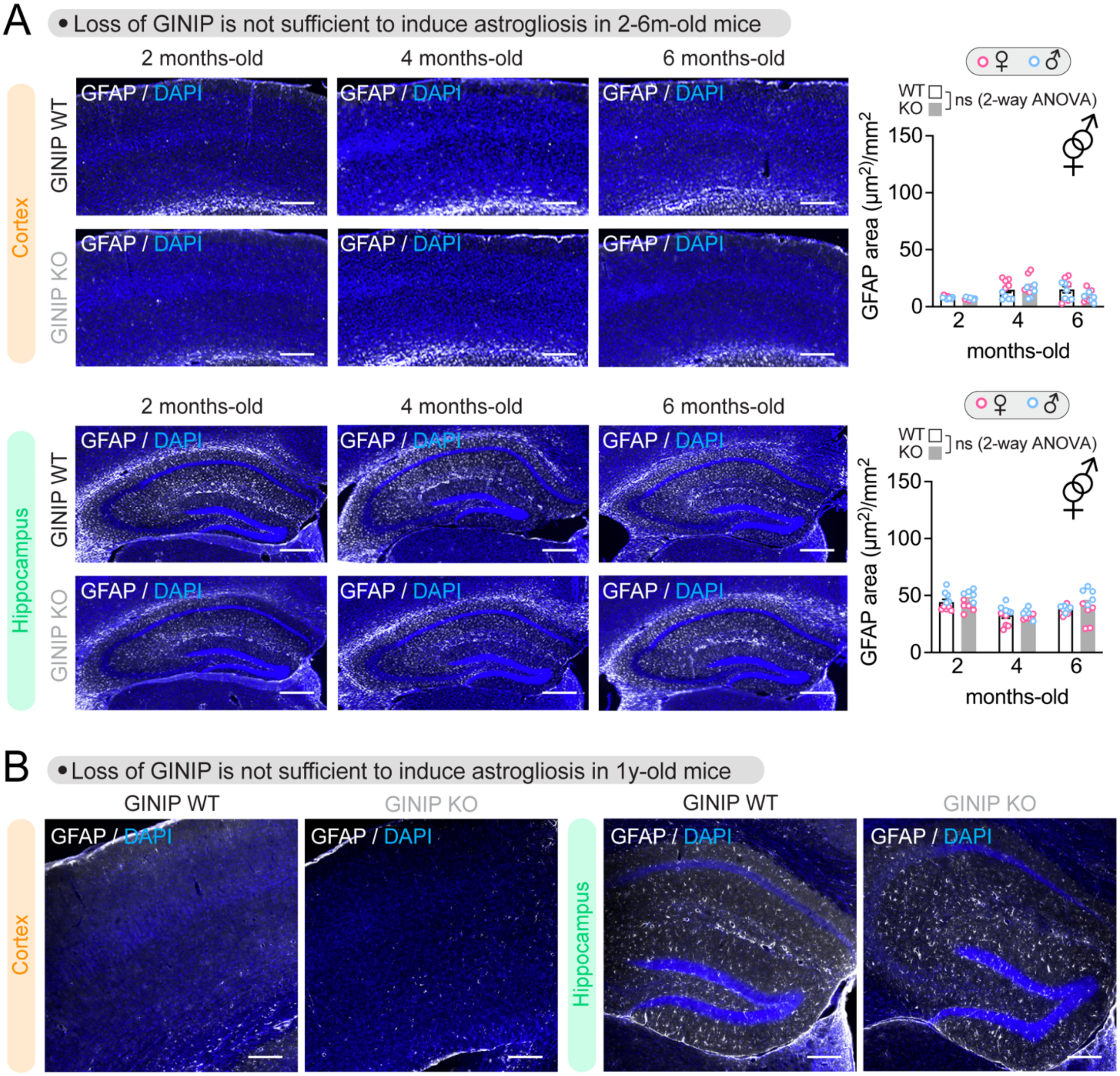


**Figure S9. Loss of GINIP does not lead to age-dependent astrogliosis in wild-type mice.**

**(A)** *Left*, loss of GINIP does not lead to astrogliosis in either the cortex (*top*) or the hippocampus (*bottom*) of non-AD, wild-type mice. Brain slices from GINIP WT and GINIP KO mice with wild-type background were stained for GFAP. All scale bars represent 200 µm. *Right*, quantification of the area of reactive astroglial staining in the cortex (*top*) and the hippocampus (*bottom*). Graphs correspond to males and females together. Mean ± SEM, n= 5 mice per genotype and sex, ns non-significant, two-way ANOVA for genotype x months, with multiple comparisons at each months using Holm-Šídák test.

**(B)** Loss of GINIP does not lead to astrogliosis in either the cortex (*left*) or the hippocampus (*right*) of 1y-old non-AD, wild-type mice. Brain slices from GINIP WT and GINIP KO mice with wild-type background were stained for GFAP. All scale bars represent 100 µm. Representative image from n= 5 mice per genotype and sex.
